# Structure-guided design of a high-performance, deep blue-light-activated channelrhodopsin, PsUltra

**DOI:** 10.64898/2026.12.18.775294

**Authors:** Héctor L. Torres Vera, Savitha Sridharan, Andrea Zazzi, Lin Zhang, Karthika Gopakumar, Benjamin E. Smith, Hillel Adesnik, Stephen G. Brohawn

**Author notes:** These authors contributed equally (Héctor L. Torres Vera, Savitha Sridharan).

## Abstract

Blue-light-activated channelrhodopsins are valuable for multiplexed optogenetics, where they can be driven independently of red-centered actuators or paired with spectrally separable activity indicators. They generate smaller photocurrents than green- and red-centered channelrhodopsins, requiring higher light intensities for reliable stimulation. PsChR2 is a deep blue-centered, sodium-selective channelrhodopsin with high unitary conductance, making it an attractive scaffold for engineering improved variants. Here we report the structure-guided optimization of PsChR2 into a high-performance variant, PsUltra. A 2.81 Å dark-state cryo-EM structure of PsChR2 shows the retinal bound in an all-*trans*, 15-*anti*, 6-*s*-*cis* geometry associated with blue-shifted absorption, and a three-part ion conduction pathway. Through targeted mutagenesis at 24 positions, we find that photocurrent amplitude and closing kinetics can be tuned separately: I77A just extracellular of the central constriction raises peak photocurrent 2.9-fold, while G142A at the retinal ring slows closing 3.3-fold. The double mutant, PsUltra, produces 6.1-fold larger peak photocurrents than wild type, with 2.5-fold higher unitary conductance, and carries 13-fold more charge per light pulse. Structures of a slow-closing PsUltra variant in dark and light-exposed states show that these substitutions act locally, widening the central constriction to increase conductance. PsUltra gives larger peak photocurrents than any channelrhodopsin tested, including ChRmine. It is also more light-sensitive than commonly used blue-centered ChRs and drives spike-locked firing in cortical neurons at five- to seven-fold lower irradiance. PsUltra supports all-optical experiments in awake mice, driving cortical neurons at low pulse energies with simultaneous GCaMP6s imaging. We expect PsUltra to expand what is possible in multiplexed and large-scale optogenetic experiments where blue-centered actuators have been the limitation.

## Introduction

Channelrhodopsins (ChRs) are light-gated ion channels of the microbial (type I) rhodopsin family characterized by a seven-transmembrane-helix (TM1–TM7) fold enclosing a retinal chromophore ligated to a lysine through a protonated Schiff base. Light absorption isomerizes the retinal and initiates a photocycle that couples rearrangements in the helix bundle to channel gating.^1,2^ Expressed heterologously, cation channelrhodopsins are widely used as optogenetic actuators, driving voltage changes in genetically targeted cells with millisecond precision.^1,3,4^

Several properties determine how useful a ChR is as an actuator: photocurrent amplitude, light sensitivity, ion selectivity, desensitization, opening and closing kinetics and action spectrum.^1^ Photocurrent amplitude is the product of the number of channels at the membrane, their unitary conductance, and their open probability. Cation-conducting channelrhodopsins (CCRs) share a three-part ion conduction pathway and a conserved set of residues around the retinal Schiff base.^5,6^ These residues, those that form the retinal pocket, and residues along the conduction pathway are the key determinants of channel properties.^1,7–9^ Attempts to improve ChR properties for different optogenetic applications have drawn on natural ChR diversity and structure-guided mutagenesis.^1,7–12^ Two limits recur. First, amplitude and kinetics are typically coupled, so gains in photocurrent come at the cost of slower closing, and faster closing at the cost of photocurrent.^7–9^ Second, engineered spectral shifts rarely exceed 30 nm, and mutations to achieve them typically reduce photocurrent, so the most blue- and red-centered actuators in use are built on natural scaffolds.^11,13–15^ Structures of the blue-centered streptophyte KnChR and the red-centered chlorophyte Chrimson identified retinal-ring geometry together with counterion and retinal pocket electrostatics as mechanisms that tune absorption wavelength.^13,16^ Despite these insights, the properties of a given ChR remain difficult to predict from sequence alone.

Engineering on red-centered ChR scaffolds has produced actuators that combine large photocurrents with high light sensitivity, to the point that hundreds of cells can be driven individually under two-photon illumination.^12,17^ Blue-light excitation has no comparable option. Since large spectral shifts have been challenging to engineer, applications that require blue excitation depend on naturally blue-centered ChRs. Paired with a red-centered ChR, they allow two neural populations to be driven independently; paired with a red-centered Ca2+ or voltage indicator, they allow stimulation and readout in the same preparation.^1,12,14,16^ Both applications are demanding, as spectral separation is only useful if the actuator can be driven to threshold within its own band. This is most acute in two-photon holographic stimulation, where the available light is divided among many targets and the photocurrent each cell generates sets how many cells can be recruited at once.^12,17^ Blue-centered PsChR2, KnChR, CoChR, NlCCR and TsChR, and engineered variants such as CheRiff and PsCatCh2.0, all generate smaller photocurrents than the best green- and red-centered ChRs.^10,13,15,18,19^ Moreover, channel engineering has been limited by a lack of available structures, with streptophyte KnChR the only naturally blue-centered ChR for which a structure has been reported.^13^ The determinants of spectrum, conductance and kinetics among the blue-centered chlorophyte ChRs are unknown.

PsChR2 from *Platymonas/Tetraselmis subcordiformis* is a compelling blue-centered ChR for experimental structure determination and further optimization. It is among the most blue-centered natural ChRs known, with an absorption maximum near 437 nm and a cellular action spectrum peak at 445 nm.^20^ It has high unitary conductance and selectivity for Na^+^ over protons, reducing concerns about cellular acidification associated with proton-conducting ChRs.^20^ It shares 87% and 68% sequence identity with TsChR and TcChR, so its architecture is representative of the blue-centered chlorophyte ChRs.

Here we determine the cryo-EM structure of PsChR2 in the dark state and use it to guide the engineering of a high-performance variant. We identify the residues that hold PsChR2’s retinal in a twisted, blue-shifting geometry, describe its three-part ion conduction pathway and show by mutagenesis that photocurrent amplitude and closing kinetics can be tuned separately. Combining the two substitutions that do so yields PsUltra, which generates larger photocurrents than CheRiff and CoChR and drives spike-locked firing in cortical neurons at substantially lower light. Structures of a slow-closing PsUltra variant in dark and light-exposed states show that the substitutions act locally to widen the central constriction of the conduction pathway, and capture light-induced rearrangements at the central-gate glutamate and the retinal.

## Results

### Structure of PsChR2 in lipid nanodiscs

We purified and reconstituted wild-type PsChR2 into MSP1E3D1 lipid nanodiscs and determined its dark-state structure by cryo-EM at 2.81 Å (**Fig. 1A–C, Fig. S1, Table S1**). The map permitted de novo modeling of residues 3–262, the retinal chromophore and 36 ordered lipids. PsChR2, like other CCRs,^1,5^ is a homodimer with each protomer comprising a seven-transmembrane-helix bundle (TM1–TM7), an extracellular N-terminal region (residues 3–28) and a cytoplasmic C-terminal region ordered to residue 262.

**Figure 1.**
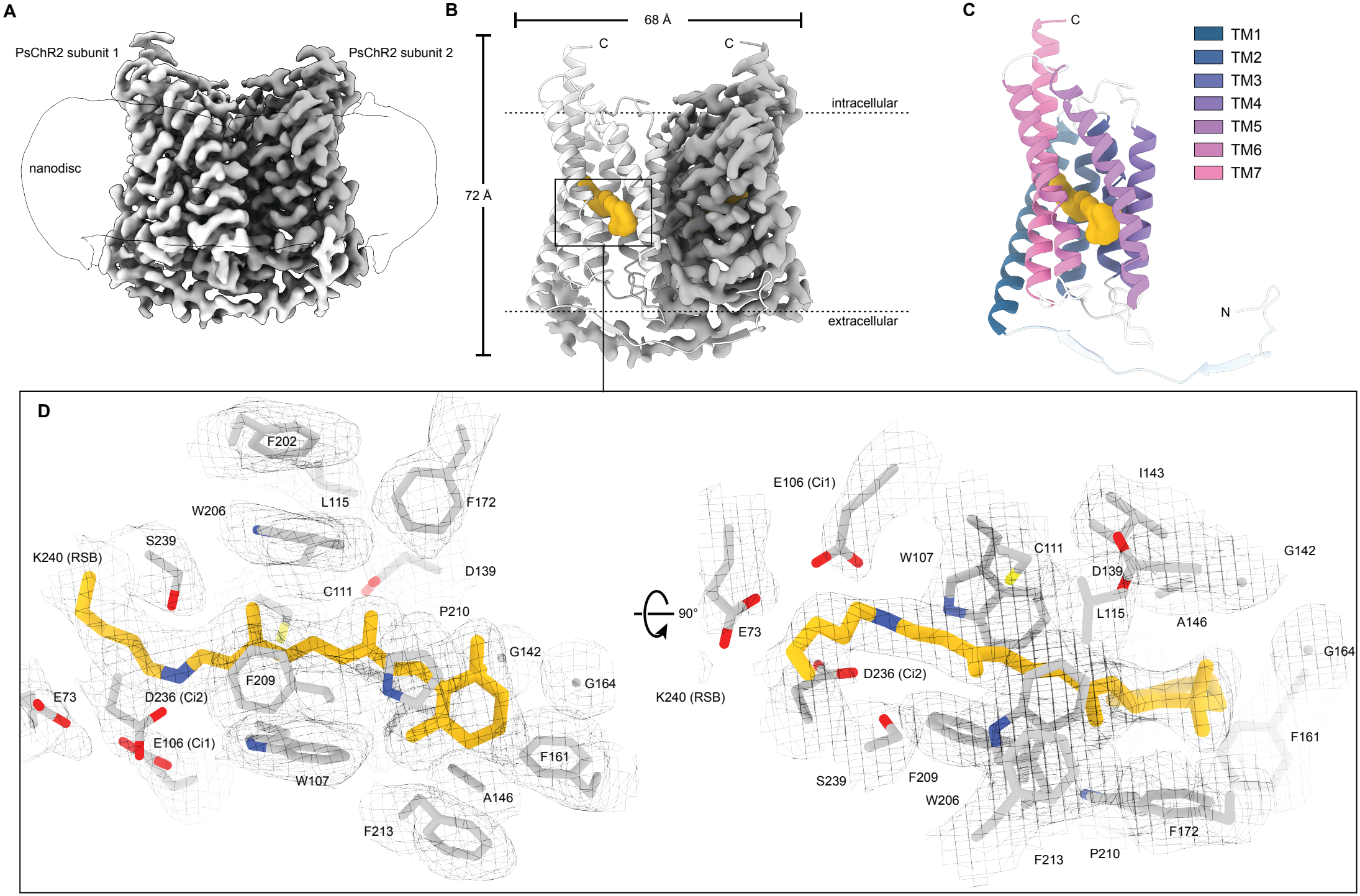
Dark-state structure of PsChR2 in MSP1E3D1 lipid nanodiscs. **(A)** Cryo-EM reconstruction of the PsChR2 dimer at 2.81 Å resolution viewed in the membrane plane, intracellular side up. Protein density is shown with protomers in grey and white, with surrounding nanodisc belt as a transparent surface. **(B)** View with one protomer shown as a cartoon and its bound retinal as a van der Waals surface in gold. **(C)** A PsChR2 protomer in the same orientation as **(B)**, colored by transmembrane helix (key at right). **(D)** Two views (90° rotation) of the retinal-binding pocket (boxed in **(B)**), showing the retinal chromophore (gold), surrounding side chains and cryo-EM density (grey mesh). K240 on TM7 (gold) forms the retinal Schiff base (RSB), flanked by the counterions Ci1 (E106) and Ci2 (D236).

The protomers interact through the extracellular N-terminal regions and transmembrane helices. The N-terminal regions form a two-stranded antiparallel β-sheet, one strand from each protomer, centered on an inter-protomer disulfide, C19-C19’, that sits on the dimer two-fold symmetry axis (**Fig. S2**). Inter-protomer N-terminal contacts are common among cation channelrhodopsins, but unlike in CrChR2, Chrimson and KnChR where they are constrained to the region above the two-fold and extend away from the membrane,^5,13,16^ the PsChR2 pairing extends nearly 30 Å from the two-fold axis parallel to the membrane plane, strapping the protomers together across the extracellular face. Within the membrane, the protomers pack mainly through TM3 and TM4, as in other CCRs, with smaller contributions from TM2 and TM5.

### A 6-s-cis retinal in a constrained ring pocket

The retinal chromophore is bound to K240 on TM7 through a protonated retinal Schiff base (RSB), stabilized by two carboxylate counterions, E106 and D236, 3.3–3.9 Å from the Schiff base nitrogen (Ci1 and Ci2, **Fig. 1D**). The DC-gate pair that modulates channel kinetics in other ChRs, C111 and D139, flanks one side of the polyene chain. All four positions are highly conserved among CCRs (E123 and D253; C128 and D156 in CrChR2).^2,5^ The chromophore conformation is not. In PsChR2, the polyene chain is all-*trans*, but the β-ionone ring is rotated out of plane about the C6–C7 bond, giving a 6-*s*-*cis* geometry.

Two positions on TM4, four residues apart, determine ring geometry (**Fig. 1D**). In PsChR2, G142 contacts the gem-dimethyl group on the β-ionone ring (3.5 Å) and A146 makes the closest approach to the ring carbons (3.7–3.8 Å). In contrast, CrChR2 carries a threonine at the first position (T159) and glycine at the second (G163) (**Fig. S3**), and binds its retinal with the ring flipped, so that the gem-dimethyl and methyl-bearing ring carbons occupy exchanged positions (6-*s*-*trans*). The two arrangements are sterically exclusive, with the bulkier gem-dimethyl group pointing toward the smaller residue: modeled in the opposite orientation, the CrChR2 T159 side chain clashes with a 6-*s*-*cis* ring and the PsChR2 A146 methyl clashes with a 6-*s*-*trans* ring. Both substitutions were required to enforce 6-*s*-*cis* geometry in the CrChR1/2 chimera mutant C1C2 (T198G/G202A, replacing T/G with G/A).^11^ The same principle rationalizes the retinal orientations observed in the K^+^-selective ChRs HcKCR1 (T136/G140, 6-*s*-*trans*) and HcKCR2 (A136/A140, 6-*s*-*cis*),^21^ and the non-selective KnChR (6-*s*-*cis*).^13^ Across all available structures, a non-glycine at the second position (e.g., PsChR2 A146) accompanies a 6-*s*-*cis* ring, while a glycine accompanies 6-*s*-*trans*. Rotation of the ring from 6-s-trans to 6-s-cis shortens the conjugated system and blue-shifts absorption, by 21 nm in the engineered C1C2 variant and by 50 nm between the HcKCR1 and HcKCR2 paralogs.^11,21^

### A three-part ion conduction pathway

PsChR2 has a three-part ion conduction pathway lined by TM2, TM3, TM6 and TM7 (**Fig. 2A,B**) and interrupted by intracellular (ICS, **Fig. 2C**), central (CCS, **Fig. 2D**) and extracellular (ECS, **Fig. 2E**) constriction sites.^1,5^ In the dark state it is closed to a dehydrated Na^+^ ion (radius 0.95 Å). The pathway narrows to 0.9 Å at the ICS, 0.8 Å and 0.7 Å at the N241-lined intracellular and E73-lined extracellular layers of the CCS, respectively, and 1.2 Å at the ECS (**Fig. 2B–E)**. Analyzed identically, the dark-state structures of CrChR2 (6EID) and KnChR (9J7W) bottleneck at a comparable radius (∼0.7 Å, at the N241-lined layer of the CCS) and are likewise closed.

**Figure 2.**
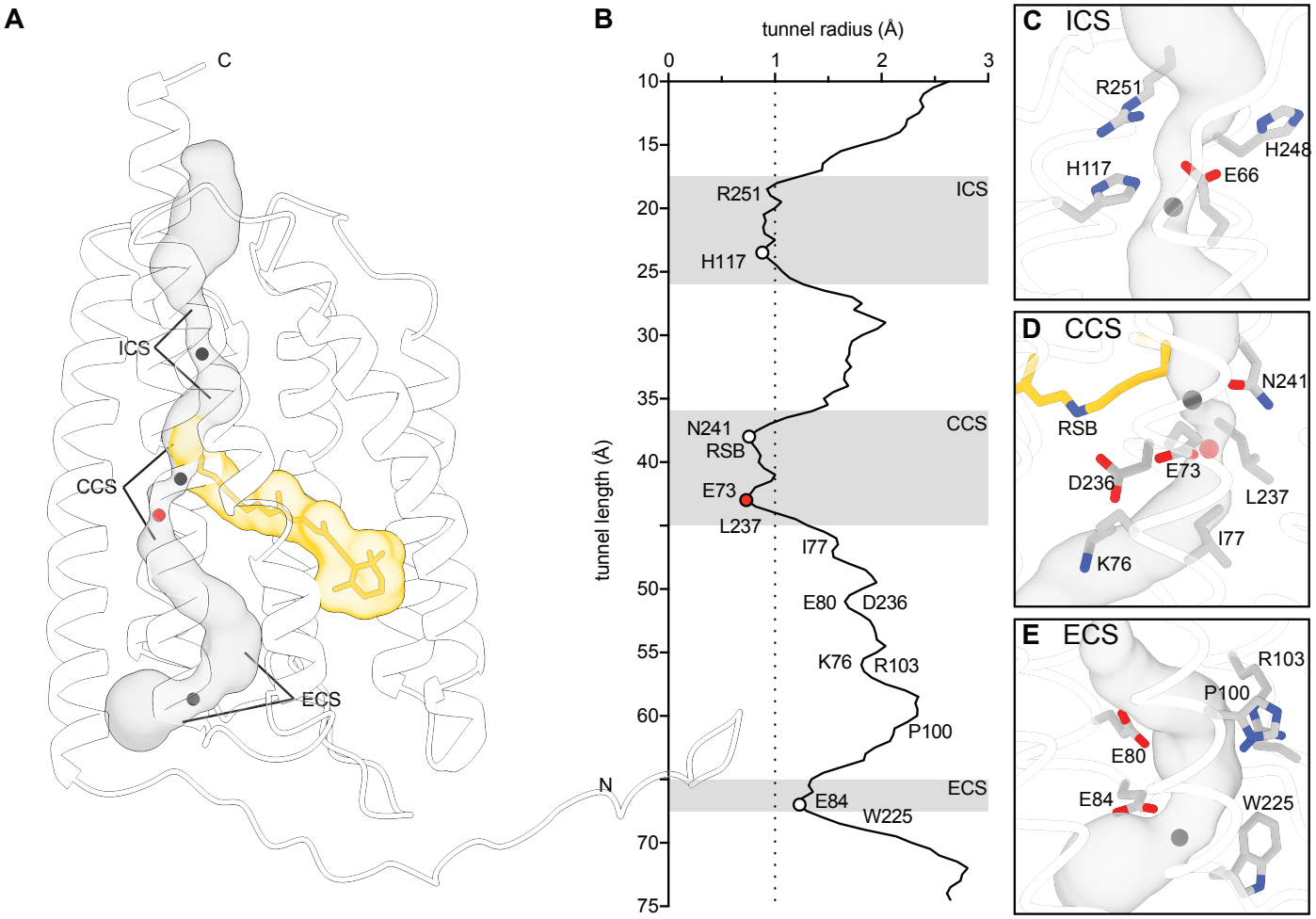
A three-part ion conduction pathway. **(A)** Cartoon of the PsChR2 protomer with the putative ion-conduction pathway calculated in CAVER 3.0 (grey surface). Retinal is shown as gold sticks within a van der Waals surface. Extracellular (ECS), central (CCS) and intracellular constriction sites (ICS) are indicated. **(B)** Tunnel radius plotted against distance along the tunnel, from the intracellular (top) to extracellular side (bottom). Shaded rectangles mark the constriction sites: the intracellular constriction (ICS, 0.88 Å), the two layers of the central constriction (CCS; N241-lined, 0.76 Å, and E73-lined, 0.73 Å (red circle)) and the extracellular constriction (ECS, 1.23 Å). Selected residues lining the pathway are labeled at their projected position along the tunnel. **(C–E)** Close-up views of the ICS **(C)**, CCS **(D)** and ECS **(E)**, with pathway-lining residues shown as sticks.

The residues lining the pathway are generally conserved (**Fig. S3**). The intracellular gate (R251, H248, Y53, E65, E66, H117), the central gate (S46, E73, D236, N241, with K76 and E106 in the wider water-mediated hydrogen-bonding network) and the extracellular core (R103, E80, E84, P100, W225, S228, H232) are each conserved or conservatively substituted relative to CrChR2 (**Fig. 2C–E, Fig. S3**). Two extracellular positions differ, and both are shared with PsChR2’s closest relatives rather than with blue-centered opsins generally: a proline (P100) where CrChR2 has glutamine, shared with KnChR, TcChR and TsChR,^10^ and a tryptophan (W225) where CrChR2 has valine, shared with TsChR and TcChR alone.

The clearest difference lies just extracellular to the central constriction, where a layer of hydrophobic residues packs between TM1, TM2 and TM7. Where CrChR2 has V94 contacting A59, which packs against L254 on TM7, PsChR2 has a bulkier isoleucine (I77) and a smaller glycine (G42), with L237 and the adjacent Q39 conserved (**Fig. 2D**). I77 sits one helical turn extracellular of the central constriction, with its side chain against the E73 carboxylate (3.3 Å), Q39 (3.8 Å) and G42 (4.1 Å), so a substitution here would likely expand the narrowest part of the pathway.

### A structure-guided screen separates photocurrent amplitude from closing kinetics

Guided by the dark-state PsChR2 structure, we chose to mutate residues lining the three constriction sites, residues contacting the retinal, the two counterions to the Schiff base and the DC pair to improve channel properties. In total we screened 31 single and combination substitutions across 24 positions, recording light-induced currents evoked by a 5 ms and 300 ms, 440 nm saturating flash from transfected CHO cells by whole-cell patch clamp at −60 mV (**Fig. 3, Fig. S4**).

**Figure 3.**
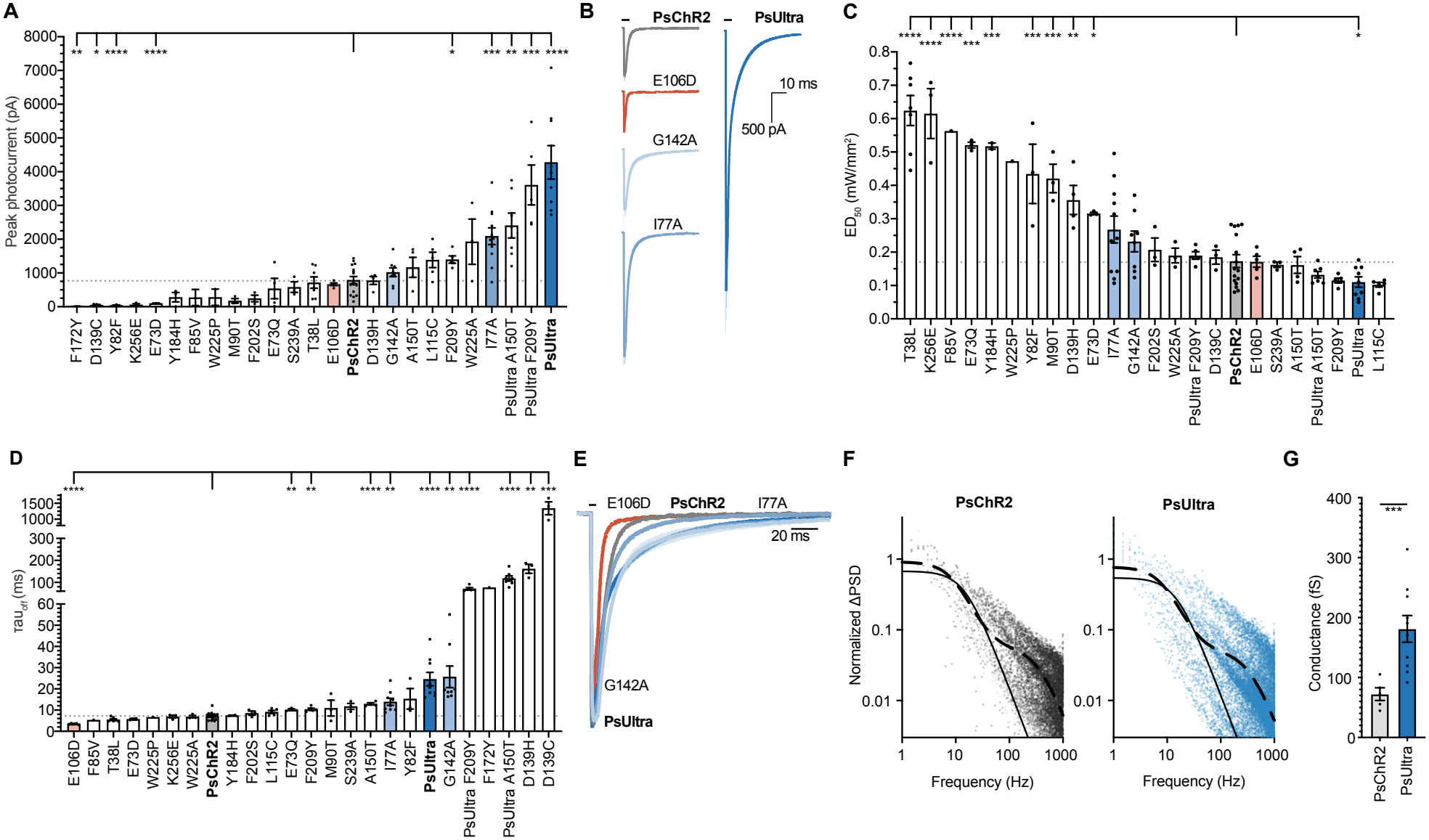
A mutagenesis screen identifies PsChR2 variants with altered photocurrent, closing kinetics and single-channel conductance. **(A)** Peak photocurrent for wild-type PsChR2 and mutants, recorded by whole-cell patch clamp in transfected CHO cells held at −60 mV under saturating 5 ms 440 nm illumination. Bars are mean ± SEM with individual cells as dots. Wild type is shown in grey; the dashed line marks the wild-type mean. Selected variants are colored (PsUltra (I77A/G142A), dark blue; I77A, medium blue; G142A, light blue; E106D, red). **(B)** Mean peak photocurrent traces with shaded SEM for wild type, E106D, G142A and I77A (left) and PsUltra (right). **(C)** Half-maximal irradiance (ED50) from peak currents at five irradiances normalized to each cell’s maximum and fitted with a Hill equation. **(D)** Closing time constant (τ_off_) for PsChR2 variants from a single-exponential fit to current decay after a saturating 5 ms 440 nm pulse. **(E)** Peak normalized mean traces with wild type, E106D, G142A, I77A, and PsUltra colored as in **(B)**. **(F)** Light-minus-dark difference power spectral density (ΔPSD) from stationary-noise recordings in cells expressing wild-type PsChR2 (left, grey) and PsUltra (right, blue). Solid lines are single-Lorentzian fits over 1–50 Hz. Dashed lines are double-Lorentzian fits over 1–1000 Hz, shown as an upper bound. **(G)** Single-channel conductance derived from single-Lorentzian fits shown in **(F)**. Bars are mean ± SEM with individual cells overlaid (wild type, n = 5 cells; PsUltra, n = 10 cells). Comparisons made with **(A,C,D)** Brown-Forsythe and Welch one-way ANOVA on log-transformed values with Dunnett’s T3 test against wild type, or **(G)** a two-tailed unpaired t test with Welch’s correction. *P<0.05, **P<0.01, ***P<0.001, ****P<0.0001. See also **Tables S2-4**.

Eleven mutations essentially abolish conduction, reducing peak photocurrent from 790 ± 105 pA for wild-type PsChR2 to ≤60 pA (**Fig. 3A, S4, Table S2**). Seven of these have currents too small to fit, including both substitutions at the Ci2 counterion (D236E, D236N) and T110A, Y52F, E181R, I114Q and A226Y. The remaining four (Y82F, F172Y, D139C, K256E) give peak currents of 14 to 59 pA.

Substituting the central-gate glutamate significantly reduces peak photocurrent in E73D (99 ± 4 pA) and slows closing in E73Q (τ_off_ 10.1 ± 0.4 ms versus 7.2 ± 0.5 ms for wild-type PsChR2).

Three mutations were made at homologous sites to those characterized in other ChRs: E106D (the Ci1 counterion, E123D in CrChR2), L115C (L132C in the CrChR2 variant CatCh) and D139H (in the DC pair, D156H in CrChR2).^5,8,9^ None reproduced the effect reported in CrChR2. In CrChR2, exchange of the Ci1 counterion glutamate for aspartate reduces photocurrent ∼10-fold and slows closing 1.5-fold (E123D);^7^ in PsChR2, however, this same substitution (E106D) does not significantly alter photocurrent (0.67 ± 0.04 nA) and accelerates closing 2-fold (τ_off_ = 3.5 ± 0.1 ms), the fastest decay of any variant tested (**Fig. 3A,B,D,E**). L115C, the substitution in CatCh (the same substitution was introduced into PsChR2 in PsCatCh2.0^8,18^), raises stationary photocurrent and slows closing in CrChR2;^8^ yet, in PsChR2, it does not significantly change photocurrent or closing rate (1.38 ± 0.23 nA; τ_off_ 9.1 ± 0.7 ms), instead strongly reducing the extent of desensitization (0.88 ± 0.01 steady state : peak current after 300 ms stimulation versus 0.39 ± 0.02 for wild type) (**Fig. 3A,D, S4C,D**). D139H, at the DC pair, was reported to increase PsChR2 photocurrent 5-fold,^9^ but we found no significant change from a 5 ms flash (0.8 ± 0.1 nA) (**Fig. 3A**). Instead, D139H essentially abolishes desensitization (steady state to peak current 0.992 ± 0.001), resulting in increased current during prolonged light stimulation (**Fig. S4D**). D139H also decelerates closing with biexponential decay (weighted τ_off_ 162 ± 21 ms). D139C closes more slowly still (weighted τ_off_ 1343 ± 202 ms) (**Fig. 3D**).

Substitutions along the conduction pathway and against the retinal chromophore give separable changes in photocurrent and closing kinetics. I77A, in the hydrophobic layer just extracellular to the central constriction, produces the largest increase in amplitude of any single substitution, 2.9-fold over wild type (2.1 ± 0.2 nA; **Fig. 3A**), with only modestly slower closing (13.9 ± 1.6 ms; **Fig. 3D**). G142A, at the retinal ring, does the reverse: photocurrent is not significantly altered (1.0 ± 0.1 nA) while closing slows 3.3-fold (25.7 ± 5.1 ms).

Combining I77A and G142A gives PsUltra, which exhibits improved photocurrent and sensitivity over either mutation alone. PsUltra produces a peak photocurrent of 4.3 ± 0.5 nA, 6.1-fold greater than wild type, and τ_off_ of 24.6 ± 3.2 ms, 3.3-fold over wild type, and indistinguishable from G142A (**Fig. 3A,B,D,E**). Consequently, PsUltra carries 13.1-fold more charge than PsChR2 from a 5 ms flash (98.4 ± 9.7 versus 8.7 ± 1.2 pC) (**Fig. S4A**). PsUltra is more light-sensitive than either parent substitution, with a half-maximal irradiance of 0.11 ± 0.02 mW/mm^2^ versus 0.27 ± 0.04 for I77A and 0.23 ± 0.03 for G142A, neither of which differs significantly from wild type (0.17 ± 0.02 mW/mm^2^) (**Fig. 3C**). Adding a third substitution at either of two further positions, F209Y against the ring or A150T near the extracellular constriction, slows closing further (10.0-fold and 16.5-fold over wild type) with lower peak amplitudes (5.1-fold and 3.4-fold over wild type, **Fig. 3A,D, Table S4**).

To ask whether the larger current reflects a larger unitary conductance, as the structural analysis predicted, we applied stationary noise analysis to the light-evoked current. Indeed, single-channel conductance is 72 ± 11 fS for wild-type PsChR2 and 181 ± 22 fS for PsUltra, a 2.5-fold increase (**Fig. 3F,G**). The wild-type value is comparable to the previously reported ∼105 fS single-channel conductance for PsChR2 and well above the 30 to 40 fS reported for CrChR2.^20,22^

The photocurrent and light sensitivity gains in PsUltra make it a promising blue-centered actuator, so we next characterized its ion selectivity, activation kinetics and desensitization. PsUltra retains the selectivity of PsChR2, with indistinguishable reversal potentials measured from current-voltage families (17.0 ± 1.5 and 17.4 ± 1.3 mV) (**Fig. S4B,C**). It activates faster than any other construct tested, with a τ_on_ of ∼0.4 ms versus ∼0.8 ms for wild type during 300 ms stimulation (**Fig. S4G**). It also desensitizes less than PsChR2, with 0.61 of the peak current remaining at the end of the stimulus versus 0.39 for wild type, while single substitutions desensitize to intermediate levels (I77A 0.57, G142A 0.49) (**Fig. S4D–F**). Closing time constants were comparable after 5 ms and 300 ms stimulation across constructs (**Fig. S4H**). PsUltra therefore combines larger photocurrents, greater light sensitivity, faster activation and reduced desensitization with the high Na^+^ over proton selectivity of PsChR2, at the expense of only modestly slower closing.

### Structures of PsUltra-A150T in the dark and after illumination

To understand how the substitutions act on the channel, and whether we could observe how the conduction pathway responds to light, we turned to PsUltra-A150T (I77A/G142A/A150T), which closes 16.5- and 5.0-fold more slowly than PsChR2 or PsUltra, respectively, and is therefore a better candidate for trapping short-lived light-exposed states, as was done for the slow-cycling HcKCR1 C110A variant.^23^ We determined a dark-state structure of PsUltra-A150T to 2.81 Å resolution (**Table S1, Fig. S5)**, as well as two light-exposed structures from a single dataset collected from grids illuminated with high-intensity blue light for 22 ms immediately prior to vitrification in liquid ethane (**Table S1, Fig. S6, S7**), all in GDN detergent. The two classes from the light-exposed dataset were identified by focused three-dimensional classification, resulting in roughly 50% of particles per class, and refined to 2.79 and 3.12 Å resolution (**Fig. S7**).

The PsUltra-A150T structures are overall similar to wild-type PsChR2 apart from resolving an additional 21 C-terminal residues (263 to 283), which extend about 20 Å beyond the intracellular gate and fold back against the TM3–TM5 face. PsUltra-A150T and PsChR2 dark states superpose with Cα RMSD of ∼0.3 Å, and the light-exposed classes superpose on the dark variant with Cα RMSD of 0.17 Å to 0.25 Å, with no major rearrangements of transmembrane helices. The three substitutions and the response to light therefore result in local structural changes.

In the dark PsUltra-A150T structure, both halves of the central constriction are wider than in wild type, the N241-lined intracellular half less so (0.9 Å versus 0.8 Å) than the E73-lined extracellular half (∼1.1 Å versus 0.7 Å) (Fig. 4A,B). I77A lies one helical turn extracellular of the central constriction. In wild type the isoleucine packs against the E73 carboxylate (3.3 Å), Q39 (3.8 Å), G42 (4.1 Å) and L237 (4.9 Å); alanine at this position opens all four contacts (to 5.1, 5.5, 5.0 and 7.8 Å) without otherwise rearranging the layer, and the side chain sits about 2 Å further from the conduction pathway (5.2 Å versus 3.2 Å, measured from the closest side chain atom to the wild-type tunnel axis; **Fig. 4A,B**). The wider constriction at this site is a plausible structural correlate of the 2.5-fold higher unitary conductance measured for PsUltra (**Fig. 3F,G**). In contrast, G142 borders the chromophore directly. In wild type, G142 leaves a pocket holding a single ordered water bounded by T171, D139 and the β-ionone ring; in PsUltra-A150T, no water is modeled there (**Fig. 4C**).

**Figure 4.**
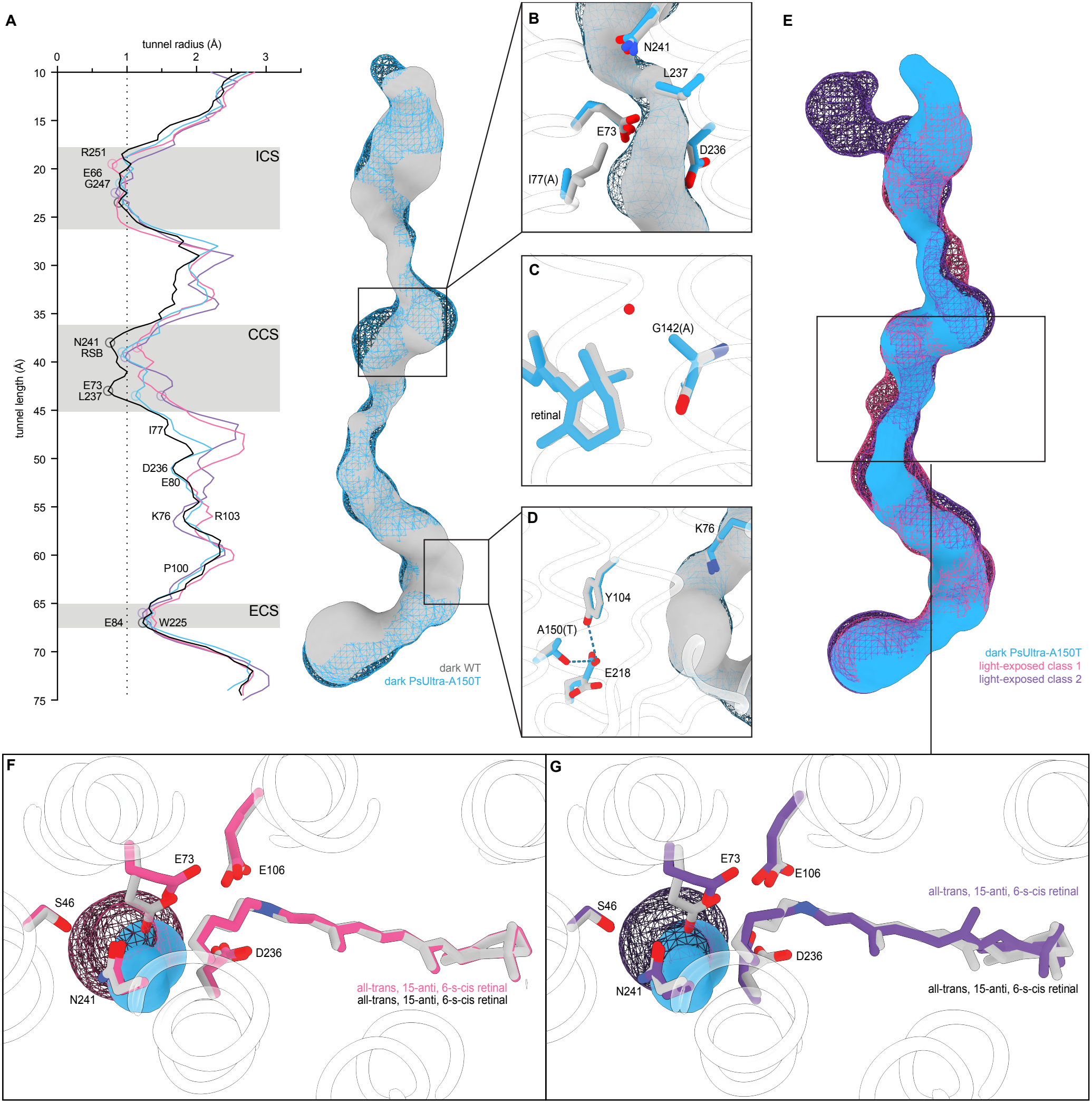
Structures of PsUltra-A150T in dark and light-exposed states. **(A)** Left, tunnel radius plotted against distance along the pathway for dark wild-type PsChR2 (black), dark PsUltra-A150T (blue), and light-exposed PsUltra-A150T class 1 (pink) and class 2 (purple). Shaded rectangles mark the intracellular (ICS), central (CCS) and extracellular (ECS) constriction sites; selected pathway-lining residues are labeled at their projected position along the tunnel. Right, calculated pathways of dark wild-type PsChR2 (solid grey) and dark PsUltra-A150T (blue mesh), in the orientation of **(A)**. **(B**–**D)** The three substitution sites of PsUltra-A150T (blue) overlaid on wild-type PsChR2 (grey), with each model’s calculated pathway (wild type, solid grey; PsUltra-A150T, blue mesh): **(B)** I77A and expansion of CCS, **(C)** G142 beside the retinal (with backbone shown for PsChR2 and water molecule absent in PsUltra-A150T) and **(D)** A150T with hydrogen-bond network with Y104 and pore-lining E218 only in PsUltra-A150T structure. **(E)** Calculated pathways of dark PsUltra-A150T (solid blue) and of light-exposed class 1 (pink mesh) and class 2 (purple mesh), in the same orientation; the boxed region is shown in **(F)** and **(G). (F,G)** Overlay of dark PsUltra-A150T and light-exposed class 1 **(F)** and class 2 **(G)** around the retinal Schiff base and E73 carboxylate. The calculated ion-conduction pathway is shown for the dark PsUltra-A150T structure (solid blue) and for the light-exposed classes (mesh).

The third substitution is distant from both the chromophore and the central gate. A150 sits at the extracellular end of TM4, 7.6 to 7.9 Å from the R103-lined extracellular constriction, and threonine places a hydroxyl within hydrogen-bonding distance of the pore-lining E218 (2.9 and 3.2 Å) (**Fig. 4D**). In wild type, E218 forms a salt bridge with K157 (3.3–3.8 Å); that contact is broken in PsUltra-A150T (6.5–6.7 Å) and the E218 carboxylate rotates toward the extracellular constriction, closing on Y104 (4.6–5.0 to 3.2–3.8 Å) and R103 (5.9–6.2 Å to 4.3–4.8 Å), while the Y104 to R103 distance is unchanged (**Fig. 4D**).

Illumination produces a clear side-chain change at the central-gate glutamate (**Fig. 4F,G**). In all four dark chains (both protomers in dark PsChR2 and dark PsUltra-A150T), the E73 carboxylate points toward S46 on TM1. In all four light-exposed chains, the side chain has rotated about Cα–Cβ, pivoting the carboxylate, such that one of its oxygen atoms swings off S46 (4.3 Å to 7.3 Å) and toward the Schiff base nitrogen (6.3 Å to 4.1 Å). Measured to whichever oxygen is closer, S46 is released (4.0–4.3 Å in the dark versus 5.2–5.5 Å after illumination) and the retinylidene lysine is approached (3.9–4.3 Å versus 3.2–3.3 Å). An ordered water bound to the E73 carboxylate in the dark PsUltra-A150T structure (2.9 Å) is absent after illumination, and in class 2 is instead found on S46, roughly in the site the carboxylate vacated. The rearrangement widens the same extracellular central constriction that I77A does, from 0.7 Å in wild type to 1.1 Å in dark PsUltra-A150T and 1.4–1.5 Å after illumination (**Fig. 4A,E**).

The two light-exposed classes differ in the Schiff base environment and in the retinal conformation. The chromophore is best fit as all-*trans* and 15-*anti* in every chain and conformer, with the β-ionone ring 6-*s*-*cis* and twisted 62 to 71° out of plane. In class 1 the retinylidene nitrogen holds a salt bridge to E106 (2.9 Å in one protomer, 3.3 Å in the other), the shortest of the four structures, with the chromophore otherwise matching the dark state. In class 2 the retinylidene nitrogen disengages from E106 (3.9 to 4.2 Å), and in one protomer from D236 as well (4.2 to 4.5 Å), leaving T110 (3.3 to 3.7 Å) as its closest polar contact while E73, E106 and D236 form a mutually hydrogen-bonded carboxylate triad (2.8 to 2.9 Å). Class 2 also carries a second chromophore conformer, refined at 58 and 31% occupancy in the two protomers and twisted 29° about C11=C12 whereas every other chain is planar at that bond (0.2–4.6°).

Neither light-exposed class is captured in a conducting state. The backbone does not move (Cα RMSD 0.17 to 0.25 Å versus the dark state PsUltra-A150T), and although the E73-lined layer widens, the intracellular constriction becomes the narrowest point of the pathway in both classes (0.79 and 0.84 Å), so the calculated route remains closed to a dehydrated Na^+^ ion. We hypothesize that class 2 corresponds to a state following Schiff base proton transfer but preceding the conformational changes associated with channel opening.

### Comparison of PsUltra to established blue-centered actuators

We compared PsUltra with CheRiff and CoChR, the two blue-centered actuators in widest use. CheRiff was engineered for fast closing and reliable spike-locked stimulation,^19^ and CoChR was identified by genome mining as a blue-centered channelrhodopsin with large photocurrents.^10^ PsUltra retains the PsChR2 spectrum. The two are near superimposable with per-cell maxima of 442 ± 4 nm for PsChR2, in agreement with the 445 nm reported previously,^20^ and 448 ± 5 nm for PsUltra (**Fig. 5A**). They are shifted blue of CheRiff and CoChR (469 ± 1 and 467 ± 1 nm, respectively). High blue sensitivity and low green sensitivity are both advantages for multiplexing. On the blue flank, at 411 nm, PsUltra retains 81% of its maximal response versus 46% for CheRiff and 48% for CoChR, so it can be driven efficiently at wavelengths where the others have already fallen off. On the red flank it falls off faster, retaining 36% of its maximal response at 501 nm versus 60% and 72%, and 11% at 525 nm versus 23% and 32%, for CheRiff and CoChR, respectively, resulting in two- to three-fold less predicted crosstalk at the wavelengths used to drive a red-shifted actuator or indicator.

**Figure 5.**
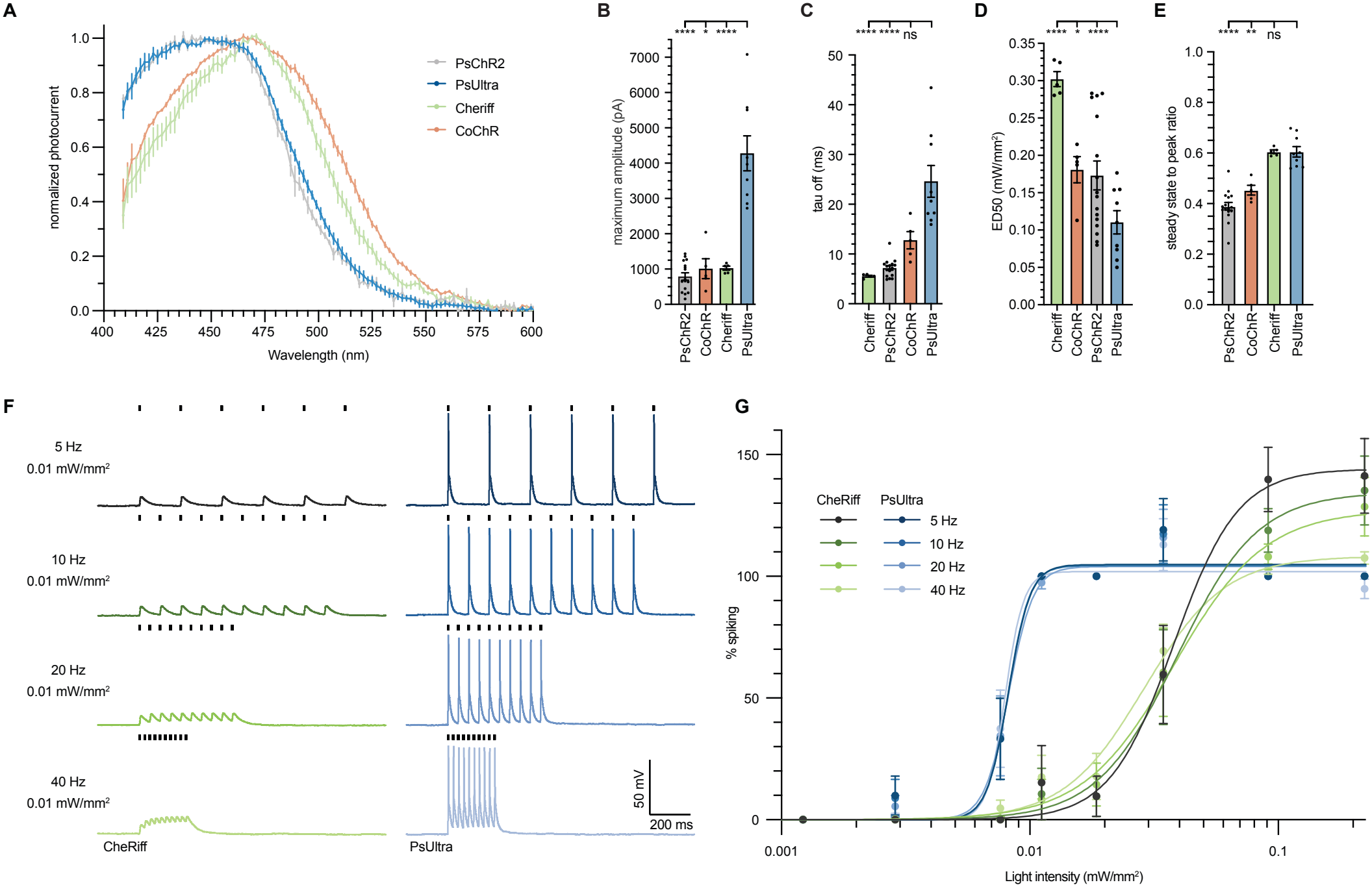
Comparison of PsUltra and established blue-centered actuators. **(A)** Normalized overlaid action spectra and comparison of **(B)** peak photocurrent, **(C)** closing time constant, **(D)** light sensitivity and **(E)** desensitization (quantified as ratio of steady state to peak current) for PsChR2, PsUltra, CheRiff and CoChR under whole-cell voltage clamp. Data are from **(B–D)** 5 ms or **(E)** 300 ms 440 nm stimulation and are shown as mean ± SEM with individual cells shown as dots in **(B–E)**. For **(A)**, PsChR2, n = 3 cells; PsUltra, n = 4 cells; CheRiff, n = 5 cells; CoChR, n = 3 cells. **(F)** Representative whole-cell current-clamp recordings of CheRiff- (greens) and PsUltra-expressing (blues) pyramidal neurons in mouse cortical slice in response to 5 ms 440 nm light stimuli in 5, 10, 20, and 40 Hz pulse trains (light intensity 0.011 mW/mm^2^). **(G)** Quantification of spike fidelity versus stimulating light intensity at varying frequency. Spike fidelity is defined as the number of evoked action potentials per light pulse and is expressed as a percentage. Values above 100% indicate more than one spike per pulse. Data are mean ± SEM (CheRiff, n = 12 cells; PsUltra, n = 7 cells). Lines are fits to the mean data with a variable-slope Hill equation. Comparisons made with **(B–E)** Brown-Forsythe and Welch one-way ANOVA on log-transformed values with Dunnett’s T3 test against PsUltra. *P<0.05, **P<0.01, ***P<0.001, ****P<0.0001, ns not significant.

Under matched voltage-clamp conditions PsUltra’s peak photocurrent is ≥4.0-fold larger than CheRiff’s or CoChR’s (4.3 ± 0.5 nA, 1.0 ± 0.1 and 1.0 ± 0.3 nA, respectively), with a τ_off_ of 24.6 ± 3.2 ms versus 5.5 ± 0.2 and 12.8 ± 1.7 ms (**Fig. 5B,C**). PsUltra is more light sensitive than either comparator, with a half-maximal irradiance of 0.11 ± 0.02 mW/mm^2^ versus 0.30 ± 0.01 for CheRiff (3.0-fold) and 0.18 ± 0.02 for CoChR (1.7-fold, not significant) (**Fig. 5D**). CheRiff is the least sensitive of the four constructs tested, requiring roughly twice the irradiance of wild-type PsChR2 (0.17 ± 0.02 mW/mm^2^). Under a 300 ms stimulus PsUltra sustains 0.61 ± 0.02 of its peak current, indistinguishable from CheRiff (0.61 ± 0.01) and above both CoChR (0.45 ± 0.02) and wild-type PsChR2 (0.39 ± 0.02) (**Fig. 5E, Fig. S4D**).

We next tested the utility of PsUltra for driving spiking in neurons, comparing it with CheRiff, which was engineered for fast closing and reliable spike-locked stimulation.^19^ In whole-cell current-clamp recordings from acute mouse cortical slice, PsUltra drives spiking at substantially lower light than CheRiff (**Fig. 5F,G**). At 0.011 mW/mm^2^, PsUltra evokes close to one spike per light pulse at every stimulation frequency tested (5 to 40 Hz pulse trains), five- to seven-fold below the intensity CheRiff requires for the same fidelity (0.059 to 0.078 mW/mm^2^, frequency dependent). PsUltra also holds one-to-one spiking across a wider range of intensities, rising modestly to 113 to 119% near 0.034 mW/mm^2^ before returning to 100% at higher irradiance. CheRiff instead does not saturate, reaching 141 ± 15% at 5 Hz due to multiple evoked spikes per pulse. PsUltra therefore drives spike-locked firing at lower light and over a broader intensity range than CheRiff.

### All-optical calcium imaging and photostimulation with PsUltra in awake mice

We next asked whether PsUltra is effective as an actuator *in vivo* and whether its blue-centered spectrum leaves room to image a green indicator in the same preparation. We expressed PsUltra together with nuclear-targeted BFP in excitatory neurons of mouse V1 by AAV injection, in mice expressing GCaMP6s, and implanted a cranial window (**Fig. 6A,B**). Neurons were targeted individually with temporally focused holographic spots to activate PsUltra and GCaMP6s was imaged at 1020 nm at 44 Hz over a 640 × 640 µm field of view (**Fig. 6A**).

**Figure 6.**
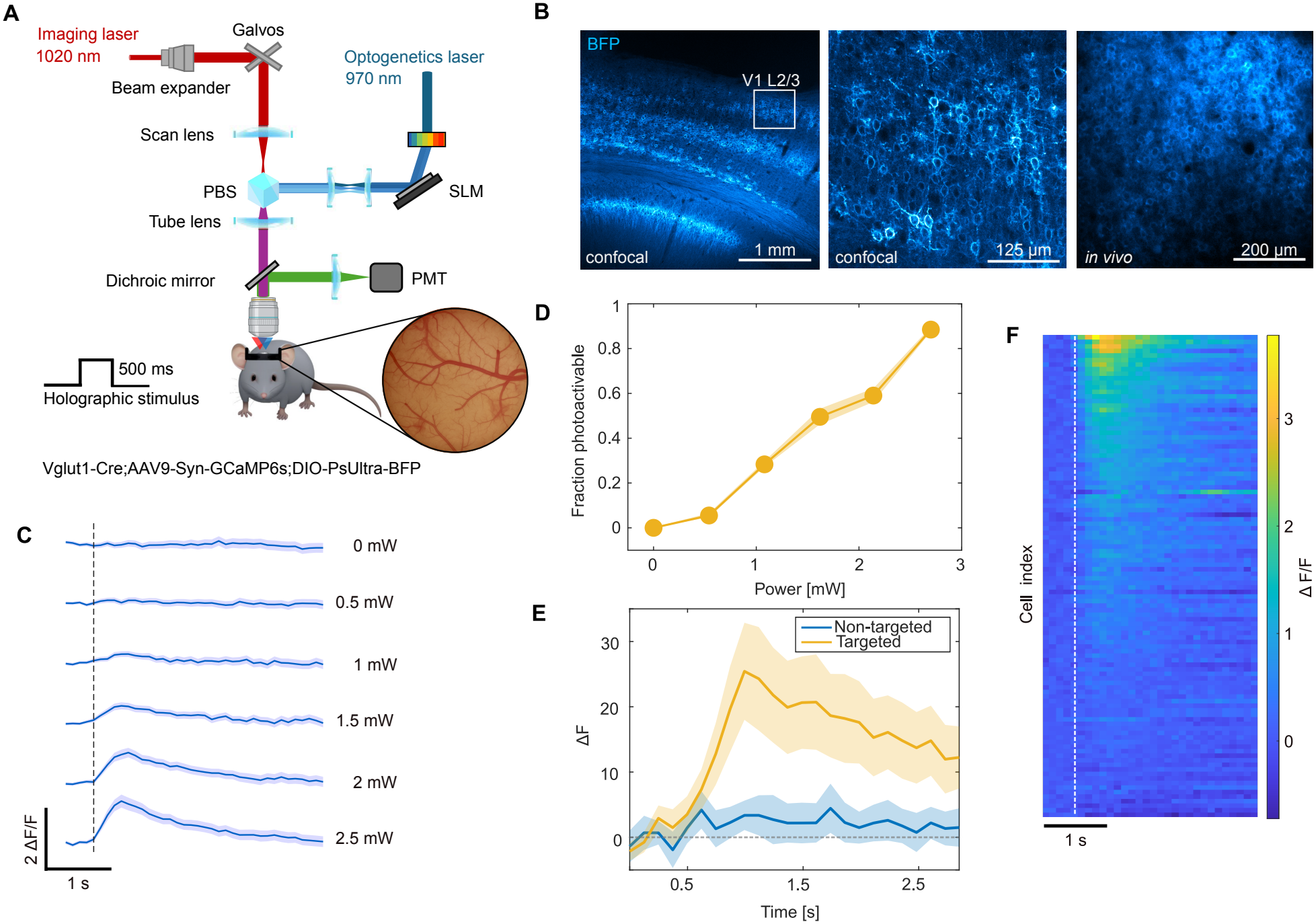
*In vivo* all-optical characterization of PsUltra potency for photostimulation. **(A)** Experimental schematic. Adult transgenic mice virally expressing calcium indicator GCaMP6s and opsin PsUltra in excitatory cells recorded with a two-photon resonant scanning microscope. Cells were holographically stimulated at a two-photon wavelength of 970 nm with a sustained stimulus lasting 500 ms. Calcium imaging is performed at 1020 nm. **(B)** Left: confocal image of pyramidal neurons expressing PsUltra fused to BFP across different cortical layers of V1. Center: magnification of the confocal image in L2/3 of V1. Right: *in vivo* two-photon image of a representative FOV. **(C)** Exemplary traces of mean population responses of cells expressing the opsin at different photostimulation powers. **(D)** Mean (±SEM) fraction of photoactivable cells as a function of photostimulation power (106 stimulated cells across 3 mice). **(E)** Mean fluorescence traces (±95% CI) of non-targeted (blue, n = 213) and photostimulated (yellow, n = 119) cells during the first trial of each imaging session. The absence of a measurable fluorescence increase upon imaging onset, compared with optogenetically evoked responses, indicates negligible functional crosstalk between the imaging laser and PsUltra. **(F)** Fluorescence evoked response of opsin-expressing cells stimulated with 2.5 mW. The dashed line indicates the photostimulation onset.

PsUltra drove Ca^2+^ responses in individually targeted neurons in awake mice, and recruitment scaled with power (**Fig. 6C,D**). Across 106 targeted cells in 3 mice, the fraction of cells photoactivated rose from 0.06 ± 0.02 at 0.55 mW (2.2 nJ per pulse) to 0.89 ± 0.03 at 2.7 mW (11 nJ), with half the population recruited near 1.6 mW (6.3 nJ). Mean population responses grew monotonically over this range and were apparent in single-cell traces from 1 mW (4 nJ) upward (**Fig. 6C,D**). To verify imaging at 1020 nm did not itself drive the targeted cells, we analyzed Ca^2+^ dynamics at the onset of imaging during the first trial of each session, following several seconds without any laser scanning. Unintended activation of the opsin by the imaging laser would be expected to show an increase in fluorescence following imaging onset. We averaged the fluorescence traces of 213 non-targeted neurons and compared them with those of the holographically stimulated neurons, which served as a positive control for optogenetically evoked spiking activity. The non-targeted population exhibited negligible changes in fluorescence following imaging onset, in contrast to the pronounced calcium transients elicited by holographic photostimulation (**Fig. 6E,F**). Two-photon imaging at 1020 nm thus does not induce measurable spiking activity through unintended activation of PsUltra. PsUltra can therefore be stimulated and neuronal activity read out with a green indicator in the same preparation, with photostimulation and imaging wavelengths separated by only 50 nm.

## Discussion

The structures of the blue-centered PsChR2 reported here provide insight into determinants of ChR spectral tuning. PsChR2 natively binds retinal in a 6-s-cis geometry. Rotating the β-ionone ring out of plane about C6-C7 shortens the conjugated system, which results in blue-shifted absorption relative to 6-s-trans. In PsChR2, ring geometry is sterically determined by a G/A residue pair separated by four residues on TM4. A non-glycine at the position equivalent to PsChR2 A146 gives a 6-s-cis retinal ring in every structure known and a relative blue shift, yet does not determine where a spectrum is centered.^11,13,21^ HcKCR2 absorbs roughly 50 nm blue of HcKCR1 and still sits near 490 nm, well red of PsChR2, and the engineered pair in C1C2 moved absorption only from 476 to 455 nm.^11,21^ Contributions to absolute spectral position must come from elsewhere in the retinal pocket, which is not conserved among blue-centered channelrhodopsins. The pair itself is not fixed either, since the rule constrains only the second position: KnChR reaches 6-s-cis with an A/A pair rather than G/A. Notably, CoChR has a blue-centered action spectrum (λ_max_ 467 nm, ∼20 nm red of PsUltra) with a T/G pair like CrChR2 (**Fig. S3**),^10^ but in the absence of a reported structure, determinants of its spectrum are unknown.

We made a potent blue-centered ChR, PsUltra, by combining substitutions that act preferentially on photocurrent or on closing kinetics, and whose magnitudes then combine non-additively. I77A raises photocurrent 2.9-fold with a smaller 1.9-fold slowing of closing, while G142A slows closing 3.3-fold with no significant change in amplitude (**Table S4**). Together they give PsUltra, with 6.1-fold the wild-type photocurrent, larger than I77A alone and about 2-fold beyond the multiplicative expectation. PsUltra is also more light-sensitive than either parent or wild type. The same pattern holds for closing kinetics when further substitutions are added. A150T and F209Y slow closing only modestly on their own, roughly 1.8- and 1.5-fold over wild type, yet in the PsUltra background they slow closing a further 5.0- and 3.0-fold, respectively, again 2- to 3-fold beyond the multiplicative expectation. Amplitude and closing kinetics can therefore be tuned independently, but allosteric coupling between distant sites makes the effects of combined substitutions hard to predict from the single mutants, presenting a challenge for rational engineering of these channels.

Structures of a slow-closing variant PsUltra-A150T in dark and light-exposed states provide insight into the basis for altered channel properties and light-evoked conformational changes. A wider central constriction, near I77A, is likely to explain the 2.5-fold rise in PsUltra unitary conductance. This conductance increase accounts for part of the 6.1-fold rise in PsUltra photocurrent, with the remaining increase due to changes in expression, trafficking or maximum open probability. The structure additionally offers a mechanism for the slowed closing from A150T: the introduced hydroxyl hydrogen bonds E218, a contact the wild-type alanine cannot make, breaking the E218-K157 salt bridge and drawing the carboxylate toward the extracellular constriction. Preferential tuning of amplitude against kinetics has precedent in ChroME,^12,17^ and KnChR tunes closing more than 10-fold from a cytoplasmic domain outside the pore altogether.^13,24^

Illumination before vitrification captured structural changes at the central gate and at the chromophore. Two classes from the light-exposed dataset differ from the dark state mainly at the E73 carboxylate, without resolved helix movement, and differ from each other in retinal and Schiff base environment. In class 1 the retinylidene nitrogen retains a tight salt bridge to E106 and the chromophore sits in dark-state geometry. In class 2 the nitrogen has disengaged from E106 and a fraction of the chromophore refines as a twisted all-trans conformer. The polyene is all-*trans* and 15-*anti* in every chain and conformer, and the β-ionone ring remains 6-*s*-*cis* as in the dark structures. We interpret the E73 rearrangement, the widening of the subsite it lines and the local twist of the polyene as early structural consequences of photon absorption, following Schiff base proton transfer but preceding the conformational changes associated with channel opening. Still, at these resolutions, and given how small the differences between states are, each resolved class may be an average over more than one state, and ordering these events will require structures of additional photocycle intermediates.

Neither light-exposed class is open, with the pore in both too narrow to conduct. This is unlikely to be because the channels had closed before vitrification. Illumination was continuous through the 22 ms immediately preceding vitrification, much shorter than the closing time constant of PsUltra-A150T (118 ms after a 5 ms flash, 174 ms after a 300 ms step), so most channels that opened should have remained open. A more likely explanation is that the open state occupies too small a fraction of the particles to be separated by classification. That could follow from a low maximum open probability, which we have not measured, or from differences in the kinetics or energetics of state transitions between a cell membrane and a cryo-EM sample. Capturing an open state is therefore likely to require mutations or sample conditions that raise its occupancy during grid preparation.

PsUltra is among the most potent ChRs described, which until now have all been green or red centered. In a previous study using the same cell line, tags and rig, mean photocurrents were ∼1.8 nA for ChroME, ∼2.4 nA for ChroME2f, ∼2.7 nA for ChroME2s and ∼2.9 nA for ChRmine, with CoChR at ∼1.0 nA, matching the value we measure here.^12^ PsUltra gives ∼4.3 nA. Under matched conditions its peak photocurrent is >4.0-fold that of the blue-centered ChRs CheRiff and CoChR (**Fig. 5B**).

Against the blue-centered actuators in current use, PsUltra matches or exceeds them on every measure except closing speed. In cortical slices it drives spike-locked firing at five- to seven-fold lower light than CheRiff,^19^ holds close to one spike per pulse from 5 to 40 Hz and needs no more light at higher frequencies (**Fig. 5F,G**). It also resists desensitization, sustaining about 0.61 of peak under a 300 ms stimulus, comparable to CheRiff and above both CoChR and wild-type PsChR2. Closing is the tradeoff, near 25 ms in PsUltra versus 5.5 ms for CheRiff. Among the other most potent ChRs, PsUltra closes two to three times more slowly than the ChroME2 variants, but about twice as fast as ChRmine. For applications where closing speed matters more than amplitude, PsChR2 E106D may be the best option, closing faster than PsChR2 or CheRiff (3.5 ms after a 5 ms flash) with roughly wild-type photocurrent and unchanged light sensitivity.

*In vivo*, PsUltra offers two advantages. The first is light budget. Under two-photon holographic stimulation in awake mice, PsUltra recruits half of targeted cortical neurons at 6.3 nJ per pulse per cell (4.3 mJ/cm^2^ per pulse) and most of them by 11 nJ (**Fig. 6D**), comparable to the pulse energies required to drive the most sensitive green-centered ChRs in vivo.^12^ Pulse energy per cell sets how many cells can be driven at once, since laser power and brain heating are the limiting constraints. The second is spectral. Among blue-centered actuators, CoChR has been used for all-optical interrogation pairing a blue actuator with a red activity sensor.^25^ PsUltra is 19 nm blue of CoChR (448 versus 467 nm) and substantially more potent (**Fig. 5A,B**), with two- to three-fold less predicted crosstalk at the wavelengths used to drive a red-shifted actuator or image a red-shifted indicator. Green-centered actuators absorb strongly at the wavelengths used to image GCaMP, so conditions must be chosen carefully to limit unwanted depolarization from the imaging laser. We saw no measurable Ca^2+^ activity in PsUltra-expressing neurons during GCaMP6s imaging at 1020 nm, only 50 nm from the stimulation wavelength (**Fig. 6E**). Imaging GCaMP off its two-photon peak at 1020 nm is a compromise, but it preserves the option of green indicators, which remain the fastest and most sensitive available.^26^ For most blue-light applications we therefore expect PsUltra to be the best available choice.

## Methods

### Cloning, expression and purification of PsChR2 and PsUltra-A150T

The sequence for channelrhodopsin PsChR2 from *Platymonas/Tetraselmis subcordiformis* (GenBank: AGF84747.1, amino acids 1–324) was cloned into a custom vector based on the pACEBAC1 backbone (MultiBac; Geneva Biotech, Geneva, Switzerland) to generate the construct PsChR2—SNS—LEVLFQGP—SRGGSGAAAGSGS—sfGFP—GSS—7xHis for baculovirus-mediated expression in insect cells.^27^ A vector encoding PsUltra-A150T (PsChR2 I77A, G142A, A150T) was generated from the PsChR2 construct by PCR mutagenesis. PsChR2 and PsUltra-A150T constructs were transformed into MultiBac *E. coli* to generate bacmid according to manufacturer instructions.

Bacmid was transfected into adherent *Spodoptera frugiperda* SF9 cells in ESF 921 medium (Expression Systems, Davis, CA) using Escort IV (MilliporeSigma, Burlington, MA) to produce P1 virus. P1 virus was used to infect SF9 cells in suspension at 2 million cells/mL at a multiplicity of infection (MOI) ∼0.1 to generate P2 virus. Infection was monitored by fluorescence. P2 virus was harvested 48–72 hours post infection. P3 virus was generated in a similar manner. P3 viral stock was then used to infect Sf9 cells at 2–4 million cells/mL at a MOI ∼2–5 for large scale protein expression. At 48 hours post infection, all-trans retinal (ATR) was added to a final concentration of 10 µM from a stock in ethanol and cells continued to grow for an additional 12–16 h. Cell pellets were obtained by centrifugation at 5000 xg for 15 min, flash-frozen in liquid nitrogen and stored at −80 °C.

A cell pellet from 1 L insect cell culture was thawed and lysed by sonication in 100 mL Lysis Buffer (50mM Tris, 150mM NaCl, pH 8.0) and the following protease inhibitors: 1 mM PMSF, 1 µM E64, 1 µg/mL Pepstatin A, 10 µg/mL Soy Trypsin Inhibitor, 1 mM Benzamidine, 1 µg/mL Aprotinin and 1 µg/mL Leupeptin. The membrane fraction obtained by centrifugation at 150,000 xg for 45 min at 4°C was homogenized using an ice-cold Dounce homogenizer in 100 mL of Extraction Buffer (20 mM Tris, 150 mM NaCl, 1% DDM, 0.2% CHS, pH 8.0) and protease inhibitors (excluding PMSF). Protein was extracted by gentle stirring in a beaker for 2 h at 4°C followed by centrifugation of the extraction mixture at 33,000 xg for 45 min at 4 °C.

The resulting supernatant was placed in a beaker with 5 mL of anti-GFP nanobody coupled Sepharose resin and gently stirred for 2 h at 4°C. The resin was then collected in a glass column and washed with 25 mL of Low Salt Column Buffer (20 mM Tris, 150 mM NaCl, 0.025% DDM, 0.005% CHS, pH 8.0), 50 mL of High Salt Column Buffer (20 mM Tris, 500 mM NaCl, 0.025% DDM, 0.005% CHS, pH 8.0), and 25 mL of Low Salt Column Buffer. The resin was then resuspended in 5 mL of Low Salt Column Buffer and 0.5 mg of PPX protease and rocked gently overnight at 4°C in the capped column. Cleaved protein was eluted with an additional 8 mL of Low Salt Column Buffer and concentrated to approximately 500 µL using a 50 kDa cut-off Amicon Ultra Spin Concentrator (Millipore, Burlington, MA). The concentrated protein solution was loaded on a Superose 6 Increase column (GE Healthcare) on an NGC Chromatography System (Bio-Rad, Hercules, CA). PsChR2 was run in 20 mM Tris, 150 mM NaCl, 0.025% DDM, 0.005% CHS, pH 8.0. Peak fractions containing were pooled and concentrated prior to nanodisc reconstitution. PsUltra-A150T was detergent-exchanged during SEC by running in 20 mM Tris, 150 mM NaCl, 0.025% glyco-diosgenin (GDN). Peak fractions were pooled and concentrated to 4.5 mg/mL prior to grid freezing.

PsChR2 was reconstituted into nanodiscs formed by the membrane scaffold protein MSP1E3D1 and a mixture of lipids (DOPE:POPS:POPC at a 2:1:1 molar ratio (Avanti Polar Lipids, Alabaster, AL)) at a final molar ratio of 1:4:4000 (PsChR2 monomer:MSP1E3D1:lipid mixture). Lipids solubilized at 10 mg/mL in Nanodisc Formation Buffer (20 mM Tris, 150 mM NaCl, pH 8.0) and DDM to a final concentration to 10 mM were added to purified PsChR2 and the solution was mixed at 4°C for 30 min. Purified, His-tagged MSP1E3D1-tag^28^ was added and the solution was gently mixed for an additional 30 min at 4°C. 200 mg of washed BioBeads SM2 (wet weight, Bio-Rad Laboratories, Hercules, CA) was then added and the mixture was gently rotated for 12 h at 4°C. The nanodisc-containing supernatant was aspirated and centrifuged at 21,000 xg for 5 min before loading on a Superose 6 Increase column equilibrated in 20 mM Tris, 150 mM NaCl, pH 8.0. Peak fractions corresponding to PsChR2 in nanodiscs were pooled and concentrated to 2 mg/mL using a 50 kDa cut-off Amicon Ultra Spin concentrator prior to grid freezing.

### Cryo-EM sample preparation

PsChR2 in nanodiscs or PsUltra-A150T in GDN were centrifuged at 21,000 xg for 5 min at 4°C prior to grid preparation. For dark-state structures, samples were dark adapted for ≥10 minutes and vitrification proceeded with room and Vitrobot lights off. A 3.5 µL sample of protein was applied to UltrAuFoil R1.2/1.3 gold foil on gold 300 mesh grids (Quantifoil, Großlöbichau, Germany) that was glow discharged for 25 s. Sample was applied at 4 °C and 100% humidity, incubated for 5 s, blotted with Whatman #1 filter paper for 3 s at blot force 1 and plunge-frozen in liquid ethane cooled with liquid nitrogen using a Vitrobot Mark IV (FEI/ThermoScientific, USA).

For light-exposed samples, grids were illuminated during plunging using a custom-built LED device integrated into the Vitrobot. A linear array of royal-blue LEDs (Cree XLamp XE-G, XEGARY-H0-0000-000-000000K2001; dominant wavelength 450–465 nm) was fitted into the tunnel between the environmental chamber and the liquid ethane. A device controller triggered the Vitrobot plunge sequence and, after a fixed delay of 6.5 s, drove LED stimulus at 1.0 A for 500 ms. The transit time of a grid through the illuminated bore is 22 ms; the sample was therefore illuminated at full intensity for at least 22 ms immediately before and during vitrification. Scattered light reached the chamber after retraction of the chamber shutter (during grid plunging), so the sample was additionally exposed to light of lower, unmeasured intensity for up to approximately 0.2 s before entering the bore. From the minimum rated radiant flux (1.4 W per LED at 1.0 A) the irradiance averaged over the tunnel wall is calculated to be ≥16 mW/mm^2^.

### Cryo-EM data collection

See **Table S1** for data collection statistics. Grids were clipped and transferred to a G2 (PsChR2) or G3i (PsUltra-A150T) Titan Krios electron microscope operated at 300 kV and equipped with a Gatan BioQuantum energy filter with a slit width of 20 eV. Dose-fractionated images (∼50 electrons per Å^2^ applied over 50 frames) were recorded on Gatan K3 Summit direct electron detector in non-CDS mode with a pixel size of 0.7311 Å (for the PsChR2 dataset) or 0.848 Å (for PsUltra-A150T datasets). Movies were collected around a central hole position with image shift, and defocus was varied from −0.6 to −1.8 µm through SerialEM.^29^

### Cryo-EM processing

See **Table S1** for data processing statistics and **Figs. S1, S5, S7** for processing pipelines and validation. For dark-state PsChR2 in lipid nanodiscs, micrograph movies (7,007) were motion corrected with dose-weighting using MotionCor2^30^ implemented in RELION 4.0.^31^ CTFFIND-4.1^32^ was then used to estimate the contrast transfer function (CTF). Micrographs with a CTF estimated resolution worse than 4 Å were discarded, yielding 4,896 micrographs. Particle images were manually picked first with RELION 4.0 and, following 2D classification, template-based auto-picking was performed. Iterative 2D classification, ab initio reconstruction and heterogeneous refinements in cryoSPARC^33^ yielded 83,566 particles that were non-uniform refined to 3.36 Å resolution. These particles were used as input for training in Topaz,^34^ and the resulting Topaz model was used to repick particles and, after cryoSPARC classification and refinements, resulted in 172,882 particles that non-uniform refined to 3.21 Å resolution. These particles were used in two rounds of Bayesian polishing in RELION with intervening 2D classification, ab initio reconstruction and non-uniform refinement in cryoSPARC until no further improvements in map quality were observed. The final stack contained 171,520 particles and was non-uniform refined to 2.81 Å resolution. UCSF pyEM^35^ was used for conversion of files from cryoSPARC to RELION formats, and symmetry was not imposed during refinement steps.

For dark-state PsUltra-A150T in GDN, micrograph movies (7,696) were patch motion corrected and CTF fit in cryoSPARC.^33^ Micrographs with a CTF-estimated resolution worse than 5 Å, or flagged by the Micrograph Junk Detector, were discarded, yielding 5,768 micrographs. Blob picking, iterative 2D classification, ab initio reconstruction and non-uniform refinement yielded 149,151 particles that refined to 3.84 Å resolution. These particles were used to train Topaz,^34^ and the resulting model was used to repick particles. After further classification, unbinned re-extraction and reference-based motion correction in cryoSPARC, the final stack contained 89,721 particles and was non-uniform refined to 2.81 Å resolution. Symmetry was not imposed during refinement steps.

For light-exposed PsUltra-A150T in GDN, micrograph movies (9,455) were patch motion corrected and CTF fit in cryoSPARC, yielding 8,840 micrographs after curation. Blob picking, 2D classification, ab initio reconstruction and non-uniform refinement yielded 92,527 particles that were used to train Topaz. Seven iterative rounds of Topaz picking followed, each trained on the particles retained in the previous round. Particles from rounds 2–7 were pooled, and after duplicate removal, unbinned re-extraction, further classification and reference-based motion correction, 140,348 particles non-uniform refined to 2.78 Å resolution. 3D classification without alignment (K = 2, focus mask over the protein) split these into classes of 73,452 and 66,896 particles, which refined to 2.79 and 3.12 Å resolution. Symmetry was not imposed during refinement steps.

### Cryo-EM model building, refinement and analysis

See **Table S1** for structural model statistics. De novo modeling of wild-type PsChR2 into the 2.81 Å cryoSPARC non-uniform refinement map was carried out in Coot.^36^ PsUltra-A150T models were built from starting models of wild-type PsChR2 rigid-body docked into the maps. Models were real space refined using Phenix (v.2.1_6048)^37,38^ and assessed for stereochemistry and geometry using MolProbity.^39^ Analysis was carried out using Coot, ChimeraX,^40^ and CAVER 3.0.^41^ All figures were created using ChimeraX and Adobe Illustrator.

### Ion-conduction pathway analysis

Conduction pathways were calculated with CAVER 3.0 on single protomers. Models were prepared identically: one protein chain was retained together with its retinal–lysine (LYR240), waters and lipids were removed, and where a residue carried alternate conformers, the higher-occupancy conformer was kept and the alternate-location field cleared. Because wild-type PsChR2 is modeled to residue 262 and PsUltra-A150T to 283, and the additional C-terminal residues can cap the cytoplasmic end of the tunnel, the longer models were also truncated at residue 262 so that wild type and variant could be compared over identical residue ranges. CAVER was configured with probe radius 0.5 Å, shell radius 5 Å, shell depth 3 Å, average-link clustering, clustering threshold 2, maximum distance 3 Å, desired radius 5 Å and cost exponent 2. Two starting points were used per model, His255 as the primary start and Glu73 as an independent reference. Every combination of model and starting point was run and tunnels that traversed from the intracellular to the extracellular surfaces of the monomer through the ICS, CCS and ECS were analyzed. Radius profiles from different models are plotted against the wild-type profile in **Fig. 4A**.

### Electrophysiology in cultured cells

The coding sequence for PsChR2 (amino acids 1 to 324) was codon-optimized, synthesized (Integrated DNA Technologies, Coralville, IA) with C-terminal fusion to a Kir2.1 Golgi export sequence (GE), mRuby2 and a Kv2.1 soma-targeting (ST) sequence and cloned into the pCAGGS (pCAG) expression vector by In-Fusion cloning (Clontech, Mountain View, CA). The construct codes for PsChR2-GE-mRuby2-ST. For experiments in **Fig. S4**, the expression cassette was cloned into a CMV-promoter containing plasmid based on pEG. Mutations in PsChR2 were introduced by either site-directed mutagenesis or overlap extension PCR and verified by DNA sequencing.

Chinese hamster ovary (CHO-K1) cells were transfected with a pCAG-opsin-mRuby2-ST plasmid. 1–2 days after transfection, coverslips with transfected cells were transferred to the electrophysiology rig for recordings. Patch pipettes (4–7 MΩ) were pulled from borosilicate glass (Sutter Instruments) and filled with K-gluconate solution (in mM: 110 K-gluconate, 10 HEPES, 1 EGTA, 20 KCl, 2MgCl_2_, 2 Na_2_ATP, 0.25 Na_3_GTP, 10 Phosphocreatine, 295 mOsm, pH=7.45). Artificial cerebrospinal fluid (ACSF) bath solution (in mM: NaCl 119, NaHCO_3_ 26, Glucose 20, KCl 2.5, CaCl_2_ 2.5, MgSO_4_ 1.3, NaH_2_PO_4_ 1.3) with freshly added 10 μM all-trans retinal was bubbled with carbogen and perfused throughout the experiment. Temperature was maintained at 32°C with an in-line heater. Cells were stimulated with a 440 nm LED using a Spectra X light engine (Lumencor). Currents were measured at a holding potential of −60 mV with a Multiclamp amplifier and digitized at 20 kHz through a PCIe-6323 interface controlled by custom MATLAB scripts. For experiments in **Fig. S4B,C**, cells were stimulated with a 434 nm LED using a Spectra X light engine (Lumencor). Currents were measured at a holding potential of −60 mV with an Axopatch 200B amplifier and digitized at 20 kHz through a Digidata 1440B under pClamp10 control. Action spectra were recorded using a monochromator (TILL Photonics Polychrome IV). Equal photon fluxes were delivered across wavelengths by using the monochromator’s built-in intensity adjustment.

Photocurrents were evoked by 5 ms and 300 ms, 440 nm light pulses. For each cell, three sweeps of each protocol were averaged and baseline subtracted. Peak current was measured within 50 ms of light onset of the 5 ms flash at maximal intensity. Closing after the 5 ms flash was fit from light off with a single exponential over 200 ms. For constructs whose decays were better described by two components (I77A, G142A, D139H, PsUltra, PsUltra-F209Y, PsUltra-A150T), two exponentials were fit over the full 1.15 s sweep. From the 300 ms pulse, activation was fit from light onset to peak with a single exponential including an onset delay. Inactivation was fit from peak to light off with a single exponential, or with two exponentials for CheRiff, whose inactivation had two components. D139H and D139C did not inactivate. Steady-state to peak ratio was the mean current over the last 20 ms of the pulse divided by the peak. Closing after the 300 ms pulse was fit as for the 5 ms flash, with two exponentials for G142A, I77A, F209Y, W225A, L115C, PsUltra, PsUltra-F209Y and PsUltra-A150T. D139H and D139C did not fully close within the sweep after the 300 ms pulse, so the time constants reported are lower bounds. Cells without a resolvable decay (fit r^2^ < 0.5) or with unstable baselines were excluded from the kinetic analyses only. For light sensitivity, peak currents from flashes at five irradiances (0.020 to 3.71 mW/mm²) were normalized to each cell’s maximum current and fitted with a Hill equation, and ED50 is the mean of per-cell fits. All fit parameters are given in **Table S2**. Values from two exponential fits are reported as amplitude-weighted time constants (**Figs. 3, 5** and **S4** and **Table S2**) with full fit values in **Table S3**. Charge transfer was calculated as the integrated photocurrent during the saturating 5 ms, 440 nm light flash plus the integral of the fitted closing time course per cell.

### Stationary noise analysis

2–11 sweeps were recorded per cell with each 50 s sweep consisting of 25 s of continuous illumination followed by 25 s in dark. Current during the final 15 s of light stimulation was fit to a double-exponential function and the fit was subtracted from the record. Mean current was subtracted from 15 s of the dark recording after channel closing. The residual light and dark currents were each divided into three consecutive non-overlapping 5 s blocks and paired.

Power spectral densities were estimated by Welch’s method (2 s Hann segments, 50 % overlap, 0.5 Hz resolution). Line noise at 60 Hz and its harmonics ±1.5 Hz was removed from analysis. Difference spectra (ΔPSD = PSDlight − PSDdark) were calculated and averaged across all analyzed blocks and sweeps from each cell, giving one spectrum and one conductance per cell. The averaged ΔPSD was binned logarithmically (12 bins per decade) and fitted over 1–50 Hz with a single Lorentzian, *S(f) = S₀/(1 + (f/f_c_)²)*, by weighted least squares. This band was selected to bracket the measured corner frequency (2.2–23.5 Hz across cells) and excludes the instrumental floor that dominates above ∼50 Hz. Current variance was obtained as the integral *σ² = (π/2)·S₀·f_c_*, the single-channel current was calculated as *i = σ²/|ΔI|* where *ΔI* is the mean steady-state photocurrent over the same blocks, and unitary conductance was calculated as γ = i/(V_hold_ − E_rev_), with E_rev_ taken as 0 mV for reported values. A double Lorentzian fitted over 1–1000 Hz is shown and taken as an upper bound.

Sweeps with unstable baselines, incomplete recovery after light-off or visible drift were excluded by inspection of the current traces. Blocks were excluded if the photocurrent was small (|ΔI| < 150 pA), if residual drift after detrending exceeded 5 % of |ΔI|, if a discrete jump in the current was detected or if there was no excess low-frequency noise during illumination (ΔPSD ≤ 0 averaged over 1–5 Hz); the paired dark block was required to meet the same drift and jump criteria. Cells were required to retain at least three blocks for inclusion. This resulted in n = 5 cells for PsChR2 (21 sweeps and 55 blocks total) and n = 10 cells for PsChR2-I77A/G142A (43 sweeps and 109 blocks total). Reported values are mean ± SEM (one value per cell). Groups were compared with an unpaired t test with Welch’s correction. Open probability was only assumed to be greater than zero, so γ is a lower bound. The reversal potential was not measured in cells used for noise analysis, and series resistance was uncompensated (14.8–54.3 MΩ). Correcting for these factors (assuming E_rev_ = +20 mV and a membrane potential of V_hold_ − I·Rs) gave comparable conductance values (WT: 66 ± 13 fS, I77A/G142A: 189 ± 32 fS) and does not change the comparison. Analysis was performed in Python 3.11 with NumPy^42^ and SciPy.^43^

### *In utero* electroporation and brain slice recording

Electroporation was performed on pregnant CD1 (ICR) mice (E15, Charles River). For each surgery, the mouse was initially anesthetized with 5% isoflurane and maintained with 2.5% isoflurane. The surgery was conducted on a heating pad to maintain body temperature, and warm sterile phosphate-buffered saline (PBS) was intermittently perfused over the pups throughout the procedure. A micropipette was used to inject ∼2 μl of recombinant DNA at a concentration of 2 μg/μl into the left ventricle of each embryo’s brain (DNA encoding mRuby-tagged PsUltra or CheRiff and GCaMP6s at a concentration of 2:1). Fast-green (Sigma-Aldrich) was used to visualize a successful injection. Using platinum-plated 5 mm Tweezertrodes (BTX Harvard Apparatus) electrodes connected by a Y-connector to the negative pole, both sides of the embryo’s head were gently grabbed and a third electrode connected to the positive pole was placed slightly shifted below lambda to target the visual cortex and electroporated with 6 pulses at 30 V with a 1s delay using an Electro Square Porator (BTX Harvard Apparatus). After the procedure, the mouse was allowed to recover and come to term, and the delivered pups were screened for GCaMP6s expression and allowed to develop normally.

Acute coronal slices were prepared and recorded from mice (ages p10–29) as described.^12^ Mice were screened with a handheld 300 mW 594 nm laser and filter goggles for expression after decapitation and before slicing. After slicing, recordings were made from the slices with strongest expression from the densest area as judged by fluorescence.

*In vitro* slice recordings were performed on 300 µm-thick coronal slices from P20 to P22 animals in utero electroporated at E15.5 with plasmids containing mRuby-tagged PsUltra or CheRiff and GCaMP6s. Opsin positive cells in L2/3 were identified under 1P conditions. Whole-cell patch-clamp protocols were performed in ACSF (artificial cerebrospinal fluid) perfusion solution (in mM: NaCl 119, NaHCO3 26, Glucose 20, KCl 2.5, CaCl2 2.5, MgSO_4_ 1.3, NaH_2_PO_4_ 1.3) in temperature-controlled (32°C) conditions.Patch pipettes (4–7 MΩ) were pulled from borosilicate glass filaments (Sutter Instruments) and filled with K-gluconate solution (in mM: 110 K-gluconate, 10 HEPES, 1 EGTA, 20 KCl, 2 MgCl_2_, 2 Na_2_ATP, 0.25 Na_3_GTP, 10 Phosphocreatine, 295 mOsm, pH=7.45). Data was recorded at 20 kHz using 700b Multiclamp Axon Amplifier (Molecular Devices). The headstage with the electrode holder (G23 Instruments) were controlled by Motorized Micromanipulator (MP285A, Sutter Instruments). All data was acquired and analyzed with custom code written in MATLAB using the National Instruments Data Acquisition Toolbox.

#### Surgery for *in vivo* experiments

AAV vectors were injected intracortically into V1, followed by cranial window implantation. Mice were anesthetized with isoflurane (2%) and administered 2 mg/kg of dexamethasone as an anti-inflammatory and 0.05 mg/kg buprenorphine as an analgesic. The scalp was removed, the fascia retracted, and the skull lightly etched. Following the application of Vetbond (3M) to the skull surface, a custom stainless steel headplate was secured to the skull using dental cement (Metabond C&B). A 3-mm diameter craniotomy was performed over the left primary visual cortex, and residual bleeding stopped with repeated wet–dry cycles using sterile artificial cerebrospinal fluid, gauze, and Gelfoam (Pfizer). A cranial window consisting of a 3-mm diameter coverslip glued to a single 5-mm diameter coverslip (using Norland Optical Adhesive #71) was placed over the craniotomy and permanently sealed using Ortho Jet (Lang). Animals were allowed to recover in a heated recovery cage before being returned to their home cage. Seven days after surgery, animals were habituated to head-fixation on a freely rotating circular treadmill. *In vivo* all-optical assessments of opsin potency were performed 21 days after surgery to allow for saturated opsin expression.

### Two-photon holographic microscope

*In vivo* opsin characterization was performed using a multiphoton holographic setup that was custom-built around a fast resonant-galvo two-photon raster-scanning imaging path combined with a 3D photostimulation path using a polarizing beam splitter positioned before the microscope tube lens. A femtosecond fiber laser was used for photostimulation: aeroPULSE FS50 (1030 nm, 253 kHz, 450 fs, NKT Photonics). The stimulation laser was coupled into a supercontinuum fiber to achieve a spectral broadening of ∼60 nm. A 975 nm shortpass filter (Edmund Optics 86-108) was used to isolate the blue-shifted stimulation beam. The beam was then directed onto a diffraction grating (Thorlabs GP3509N) for temporal focusing and then relayed onto a 0.5° rotating diffuser (Edmund Optics 48-513). The resulting beam illuminated the spatial light modulator (SLM, Meadowlark HSP1K-500-1200) for hologram generation. The SLM plane was relayed to the back aperture of an Olympus 20× water-immersion objective, generating custom distributions of temporally focused spots in the focal volume of the objective. Temporally focused spots had a lateral full width at half maximum of 13.7 μm and an axial full width at half maximum of 28 μm. Holographic phase masks were computed using the iterative Gerchberg–Saxton algorithm,^44^ and the intensity distribution was corrected to account for spatial variations in diffraction efficiency. The two-photon imaging path employed a Ti:sapphire lasers (Chameleon, Coherent), with external power control achieved using Pockels cells (Conoptics, Inc.). For fast raster scanning, both systems were equipped with conjugated 12 kHz resonant-galvo scanning systems. The imaging hardware was controlled using ScanImage software, while custom MATLAB code was used to control the spatial light modulator for targeted photostimulation and synchronize photostimulation with imaging.

#### *In vivo* two-photon experiments

Mice were head-fixed on a freely rotating running wheel. Imaging and photostimulation wavelengths were 1020 nm and 970 nm, respectively. Neurons co-expressing PsUltra, nuclear-targeted BFP, and GCaMP6s were automatically segmented from frame-averaged images acquired at 830 nm using custom software written in MATLAB. The centroids of the segmented masks were used to compute holographic phase masks, which were sequentially loaded onto the spatial light modulator. Images were acquired at frame rates of 44 Hz, with fields of view of approximately 640 × 640 μm². The imaging and photostimulation plane were located between 100 and 200 μm below the pial surface, and imaging power was maintained below 50 mW. Neurons were stimulated individually with a single sustained 500 ms stimulus per hologram, at average powers per cell from 0.55 to 2.7 mW measured at the sample. At the 253 kHz repetition rate of the stimulation laser these correspond to pulse energies of 2.2 to 10.7 nJ per cell, or or 1.5 to 7.2 mJ/cm^2^ per pulse over the spot area.

### 2p imaging and photostimulation data analysis

Raw calcium imaging videos were motion-corrected using Suite2p^45^ with a subpixel alignment factor of 10, followed by calcium source extraction. Extracted calcium sources were manually inspected and accepted or rejected based on their overlap with morphologically identifiable neurons. Neuropil-subtracted fluorescence traces (F), obtained using a neuropil coefficient of 0.7, were used for subsequent analysis. Holographic targets were matched to calcium sources by computing the Euclidean distances between their centroids and identifying the nearest source (<10 μm) for each target. The mean fluorescence over a baseline window was compared with the mean fluorescence within the response window. A one-sided Wilcoxon test was performed on a trial-by-trial basis to determine whether each cell was photoactivated.

### Animal subjects

All experiments on animals were conducted with approval of the Animal Care and Use Committee of the University of California, Berkeley. In all experiments we attempted to use male and female mice equally. Mice used for experiments in this study were wild-type (CD-1 (ICR) white strain, obtained from Charles River). Mice were housed in cohorts of five or fewer in a reverse light:dark cycle of 12:12 hours, with experiments occurring during the dark phase.

### Statistics

Values are reported mean ± SEM, with n the number of cells (**Tables S2, S3**). Fold-changes described are ratios of geometric means, and comparisons were made on log-transformed values. Peak photocurrent, time constants and steady state to peak photocurrent were compared with wild type (**Fig. 3, S4**) or PsUltra (**Fig. 5**) by lognormal Brown-Forsythe and Welch ANOVA with Dunnett T3 correction for multiple comparisons. ED_50_ was compared with wild type (**Fig. 3, S4**) or PsUltra (**Fig. 5**) by lognormal one-way ANOVA with Dunnett correction for multiple comparisons. Single-channel conductance (**Fig. 3G**) was compared by an unpaired two-tailed t test with Welch’s correction. Analyses were performed using GraphPad Prism and Python 3.11 with NumPy and SciPy.^42,43^

## Acknowledgements

We thank Kedar Sharma, Rick Hooy, Dan Toso and Paul Tobias at the University of California at Berkeley Cal-Cryo QB3-Berkeley Core Facility, RRID:SCR_028363, for assistance with cryo-EM data collection. We thank Mei Li at the UC Berkeley Vision Core for preparing AAVs. We thank members of the Adesnik and Brohawn laboratories for discussions and feedback on the manuscript.

## Data availability

Atomic coordinates are deposited in the Protein Data Bank (PDB) under accession codes 41CJ (PsChR2 dark), 41CK (PsUltra-A150T dark), 41CL (PsUltra-A150T light exposed class 1) and 41CP (PsUltra-A150T light-exposed class 2). Cryo-EM maps are deposited in the Electron Microscopy Data Bank (EMDB) under accession codes EMD-90751 (PsChR2 dark), EMD-90752 (PsUltra-A150T dark), EMD-90753 (PsUltra-A150T light exposed class 1) and EMD-90754 (PsUltra-A150T light-exposed class 2).

## Author contributions

H.L.T.V. prepared samples, collected data and processed data for the PsUltra-A150T cryo-EM structures. L.Z. prepared samples, collected data and processed data for the PsChR2 cryo-EM structure. H.L.T.V. and S.G.B. modeled, refined and interpreted cryo-EM structures. S.S. generated constructs and performed electrophysiology in Figs. 3, 5 and S4A, D–H. H.L.T.V. generated constructs and performed electrophysiology in Fig. S4B,C. A.Z. performed experiments in Figure 6. S.S., S.G.B. and H.A. analyzed electrophysiology data. K.G. performed in utero electroporation. B.E.S. designed and built the Vitrobot illumination system. H.L.T.V., S.S., L.Z., H.A. and S.G.B. conceived the project. H.L.T.V. and S.G.B. wrote the manuscript with input from all authors.

