## Supplementary Information for "Structure-guided design of a high-performance, deep blue-light-activated channelrhodopsin, PsUltra"

**A**

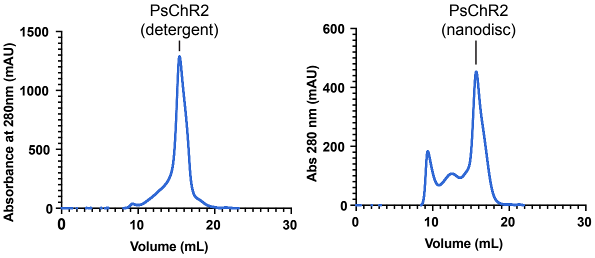

PsChR2 (detergent)
Absorbance at 280nm (mAU)
0
500
1000
1500
Volume (mL)
0
10
20
30
PsChR2 (nanodisc)
Abs 280 nm (mAU)
0
200
400
600
Volume (mL)
0
10
20
30


**B**

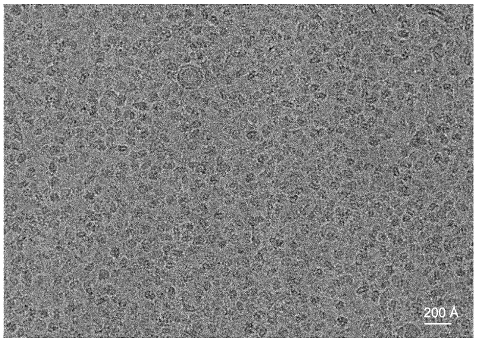

200 Å


**C**

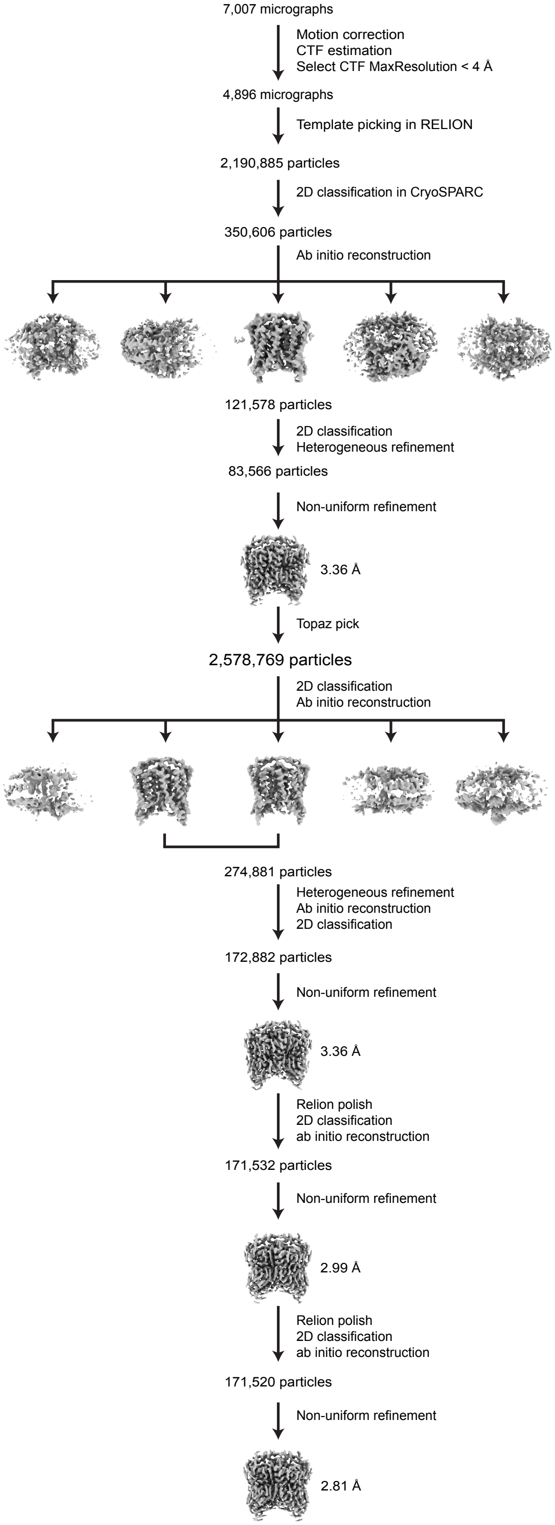

7,007 micrographs
Motion correction
CTF estimation
Select CTF MaxResolution < 4 Å
4,896 micrographs
Template picking in RELION
2,190,885 particles
2D classification in CryoSPARC
350,606 particles
Ab initio reconstruction
121,578 particles
2D classification
Heterogeneous refinement
83,566 particles
Non-uniform refinement
3.36 Å
Topaz pick
2,578,769 particles
2D classification
Ab initio reconstruction
274,881 particles
Heterogeneous refinement
Ab initio reconstruction
2D classification
172,882 particles
Non-uniform refinement
3.36 Å
Relion polish
2D classification
ab initio reconstruction
171,532 particles
Non-uniform refinement
2.99 Å
Relion polish
2D classification
ab initio reconstruction
171,520 particles
Non-uniform refinement
2.81 Å


**D**

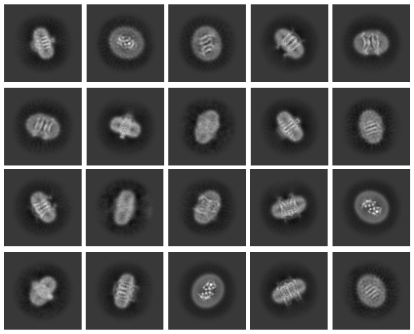

**E**

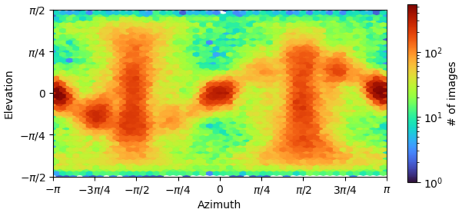

Elevation
$\pi/2$
$\pi/4$
0
$-\pi/4$
$-\pi/2$
Azimuth
$-\pi$
$-3\pi/4$
$-\pi/2$
$-\pi/4$
0
$\pi/4$
$\pi/2$
$3\pi/4$
$\pi$
# of images
$10^2$
$10^1$
$10^0$


**F**

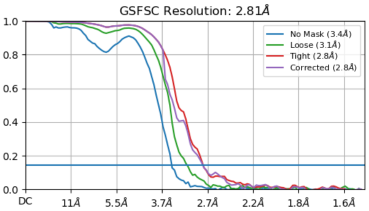

GSFSC Resolution: 2.81Å
No Mask (3.4Å)
Loose (3.1Å)
Tight (2.8Å)
Corrected (2.8Å)
1.0
0.8
0.6
0.4
0.2
0.0
DC
11Å
5.5Å
3.7Å
2.7Å
2.2Å
1.8Å
1.6Å


**G**

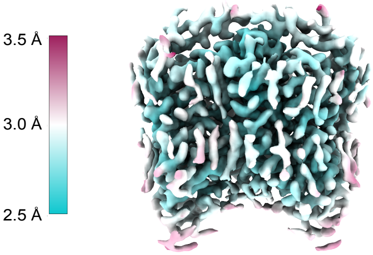

3.5 Å
3.0 Å
2.5 Å

**Supplementary Figure S1. Cryo-EM processing of wild-type PsChR2 in MSP1E3D1 lipid nanodiscs.**
**(A)** Size-exclusion chromatography of PsChR2. Absorbance at 280 nm against elution volume for PsChR2 purified in detergent (left) and PsChR2 reconstituted into MSP1E3D1 lipid nanodiscs (right). **(B)** Representative motion-corrected micrograph; scale bar, 200 Å. **(C)** Processing workflow, from 7,007 collected micrographs to the final 171,520-particle reconstruction, with the resolution reached at each non-uniform refinement indicated. **(D)** Representative 2D class averages from the particle stack used for the final reconstruction. **(E)** Angular distribution of the particles contributing to the final map. **(F)** Gold-standard FSC curves (no mask, loose, tight and corrected); the corrected curve crosses FSC = 0.143 at 2.81 Å. **(G)** The final map colored by local resolution (color scale 2.5–3.5 Å).

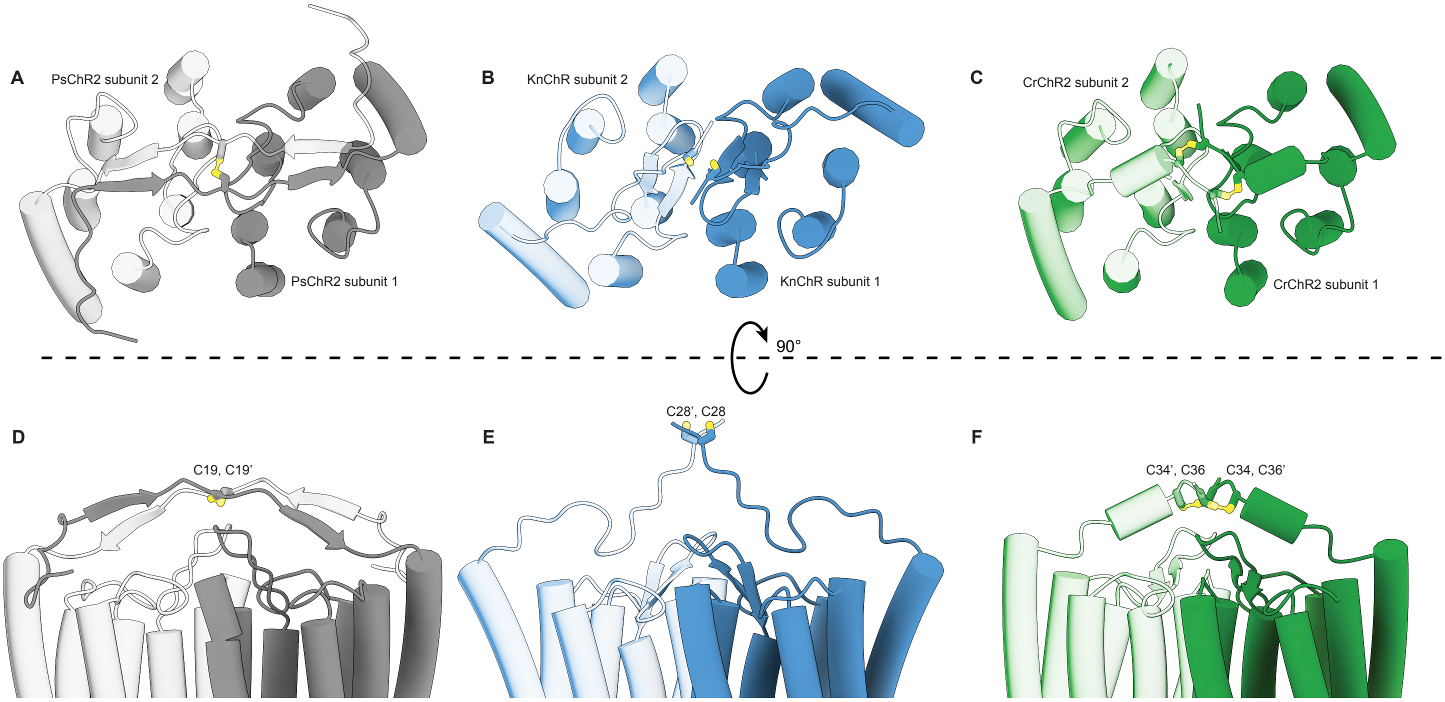



**Supplementary Figure S2. Extracellular N-terminal interactions between protomers in PsChR2, CrChR2 and KnChR.**
**(A)** PsChR2 N-terminal regions interact through a two-stranded antiparallel β-sheet that extends across the extracellular surface with an inter-protomer disulfide above the two-fold symmetry axis. N-terminal regions of **(B)** KnChR and **(C)** CrChR2 are limited to regions above the two-fold symmetry axis and extend away from the membrane plane. **(D–F)** Views rotated 90º from **(A–C)**.

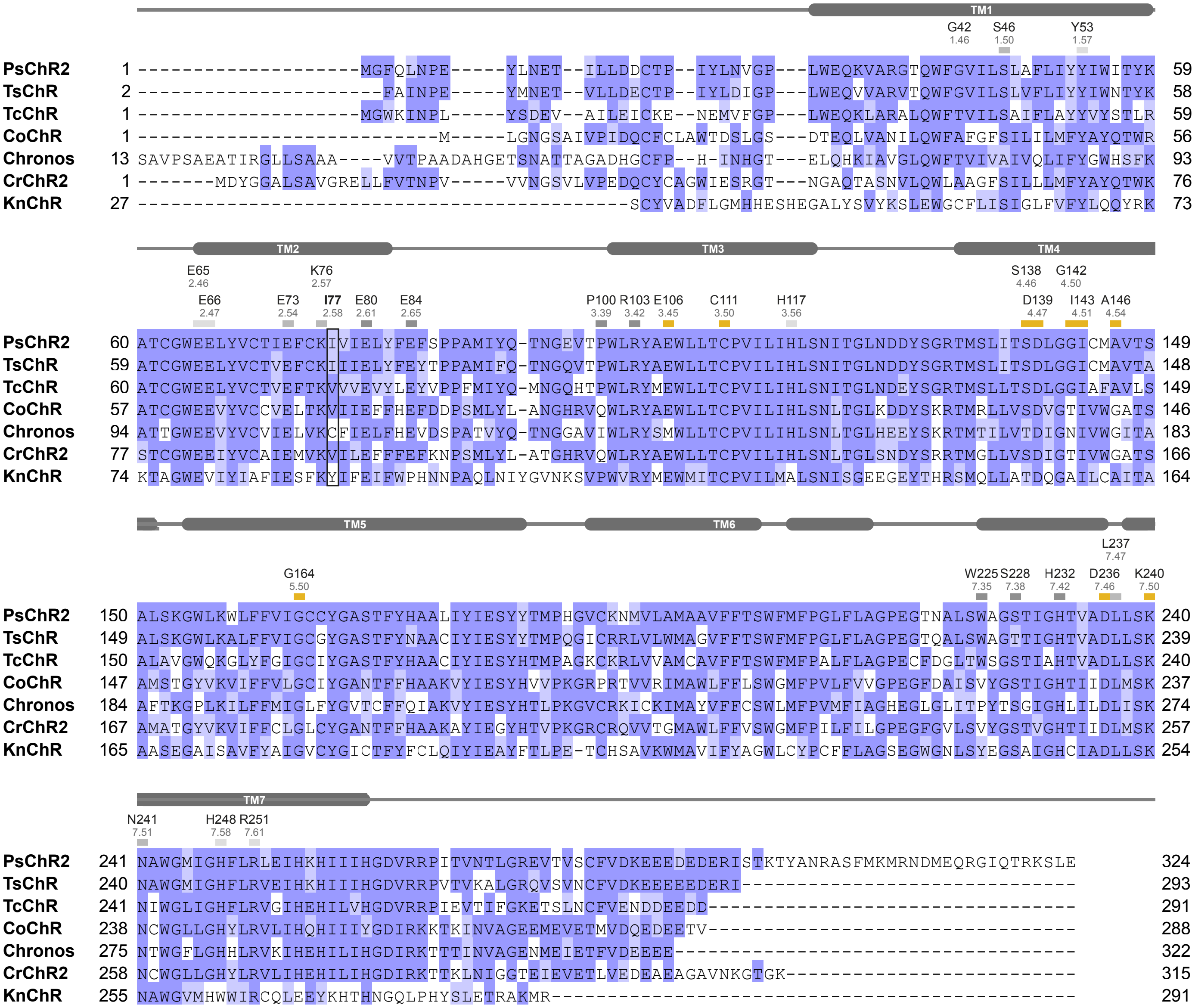


**Supplementary Figure S3. Sequence alignment of PsChR2 against selected channelrhodopsins.** PsChR2 (GenBank AGF84747.1) shares 87% and 68% sequence identity with the closest characterized chlorophyte CCRs, TsChR (GenBank AHH02155.1) and TcChR (GenBank AHH02123.1), and 37–51% with the more distant KnChR (PDB 9J7W), CrChR2 (UniProt Q8RUT8), Chronos (GenBank AHH02106.1) and CoChR (GenBank AHH02107.1). Multiple sequence alignment generated with Clustal Omega, analyzed and annotated using Jalview. Residues are colored by conservation from white to blue. Rectangles above specific residues mark them as pertaining to the ECS (dark grey), CCS (grey), ICS (light grey) or near the retinal pocket (gold). Below each residue label is the generic microbial rhodopsin residue convention.[44]

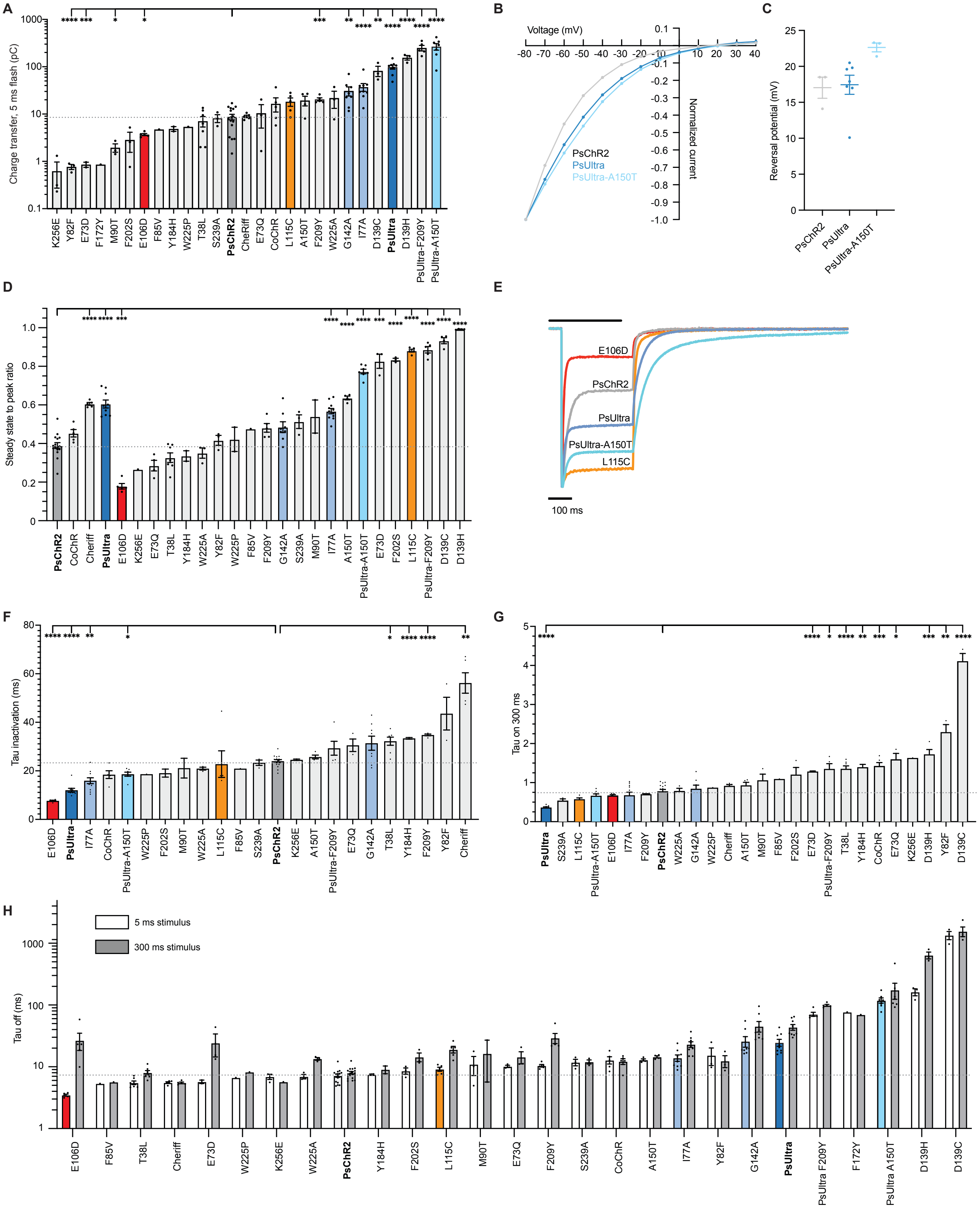


**Supplementary Figure S4. Electrophysiological characterization of PsChR2 and variants.**
**(A)** Charge transferred per 5 ms, 440 nm flash for each construct. **(B)** IV curves and **(C)** reversal potentials for PsChR2 (grey), PsUltra (blue), and PsUltra-A150T (light blue) photocurrents. **(D)** Steady state to peak current ratio, **(E)** selected construct normalized photocurrent traces, **(F)** inactivation time constant and **(G)** activation time constant ($\tau_{on}$) from 300 ms 440 nm stimulus. **(H)** Comparison of closing time constant ($\tau_{off}$) for each construct under a 5 ms (light or colored bars) and a 300 ms (dark bars) stimulus. Data are mean ± SEM with values from individual cells overlaid. Comparisons made with **(A, D, F, G)** Brown-Forsythe and Welch one-way ANOVA on log-transformed values with Dunnett's T3 test against wild type. $*P<0.05$, $**P<0.01$, $***P<0.001$, $****P<0.0001$.

**A**

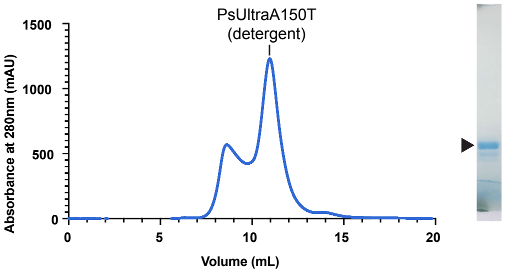

PsUltraA150T
(detergent)
Absorbance at 280nm (mAU)
1500
1000
500
0
0
5
10
15
20
Volume (mL)


**B**

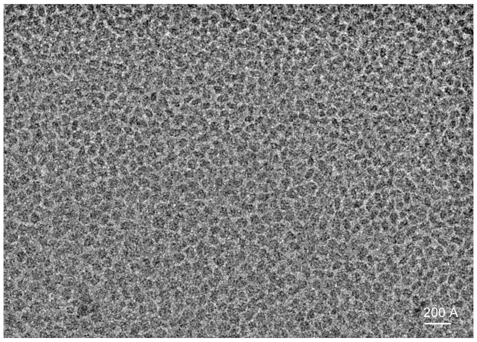

200 Å


**C**

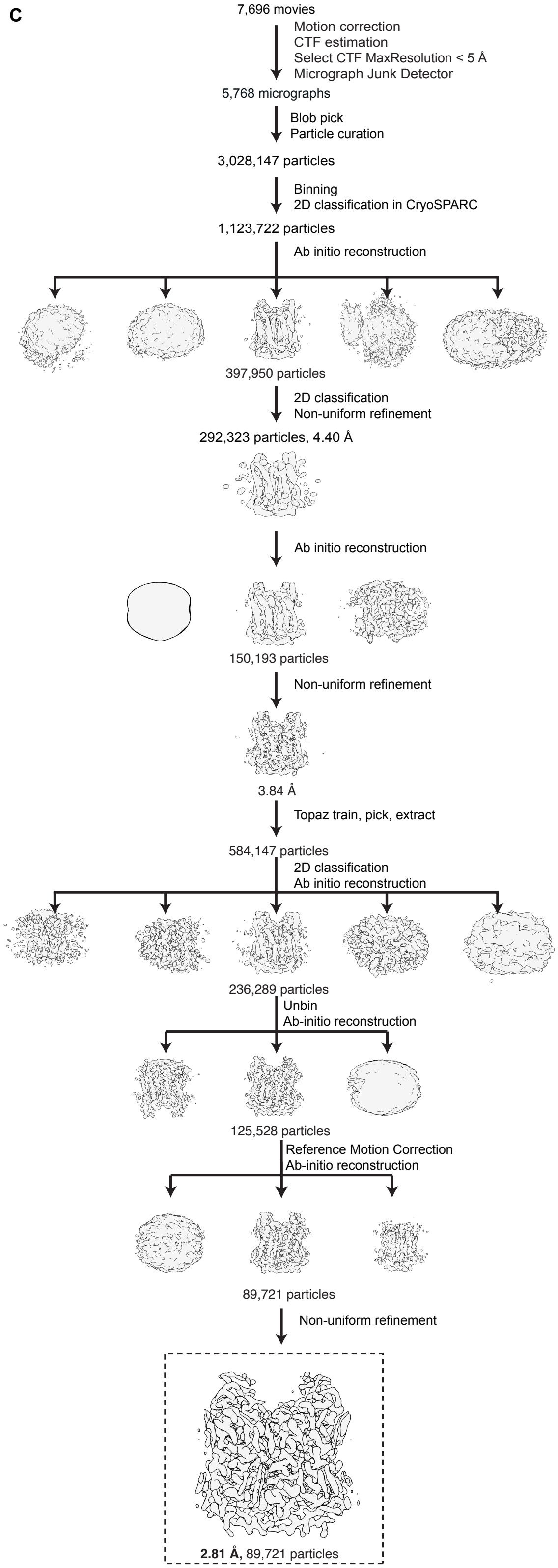

7,696 movies
Motion correction
CTF estimation
Select CTF MaxResolution < 5 Å
Micrograph Junk Detector
5,768 micrographs
Blob pick
Particle curation
3,028,147 particles
Binning
2D classification in CryoSPARC
1,123,722 particles
Ab initio reconstruction
397,950 particles
2D classification
Non-uniform refinement
292,323 particles, 4.40 Å
Ab initio reconstruction
150,193 particles
Non-uniform refinement
3.84 Å
Topaz train, pick, extract
584,147 particles
2D classification
Ab initio reconstruction
236,289 particles
Unbin
Ab-initio reconstruction
125,528 particles
Reference Motion Correction
Ab-initio reconstruction
89,721 particles
Non-uniform refinement
**2.81 Å,** 89,721 particles


**D**

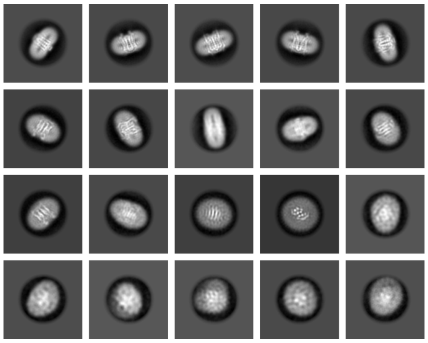

**E**

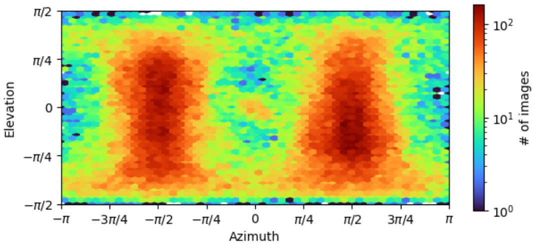

Elevation
$\pi/2$
$\pi/4$
0
$-\pi/4$
$-\pi/2$
$-\pi$
$-3\pi/4$
$-\pi/2$
$-\pi/4$
0
$\pi/4$
$\pi/2$
$3\pi/4$
$\pi$
Azimuth
$10^2$
$10^1$
$10^0$
# of images


**F**

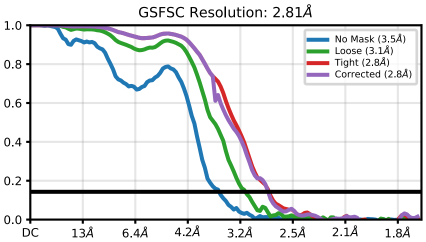

GSFSC Resolution: 2.81Å
1.0
0.8
0.6
0.4
0.2
0.0
DC
13Å
6.4Å
4.2Å
3.2Å
2.5Å
2.1Å
1.8Å
No Mask (3.5Å)
Loose (3.1Å)
Tight (2.8Å)
Corrected (2.8Å)


**G**

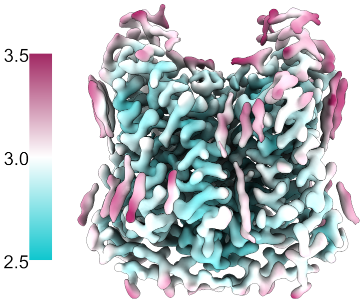

3.5
3.0
2.5

**Supplementary Figure S5. Cryo-EM processing of dark-state PsUltra-A150T in GDN.**
**(A)** Size-exclusion chromatography of PsUltra-A150T. **(B)** Representative motion-corrected micrograph; scale bar, 200 Å. **(C)** Processing workflow, from 7,696 collected micrographs to the final 89,721-particle reconstruction, with the resolution reached at each non-uniform refinement. **(D)** Representative 2D class averages from the particle stack used for the final reconstruction. **(E)** Angular distribution of the particles contributing to the final map. **(F)** Gold-standard FSC curves (no mask, loose, tight and corrected); the corrected curve crosses FSC = 0.143 at 2.81 Å. **(G)** The final map colored by local resolution (color scale 2.5–3.5 Å).

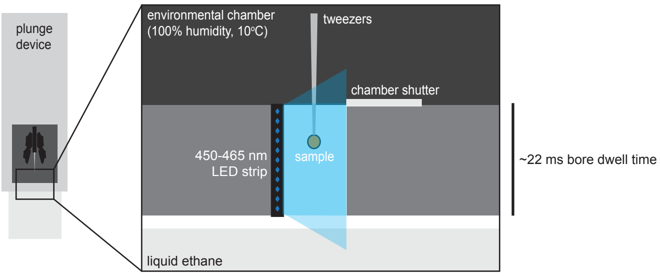


**Supplementary Figure S6. Schematic of device for light-stimulation during cryo-EM grid preparation.**
A linear array of royal-blue LEDs (dominant wavelength 450–465 nm) lines the bore between the environmental chamber (100% humidity, 10 °C) and the liquid ethane and is triggered by the plunge sequence (see Methods; design files and firmware at https://github.com/Llamero/Cryo_Plunger_LED_Array). The grid traverses the illuminated bore in approximately 22 ms and is illuminated at full intensity throughout the bore; scattered light (blue shading) also reaches the environmental chamber after chamber shutter retraction, so the grid is exposed to weaker light of unmeasured intensity before it enters the bore.

**A**

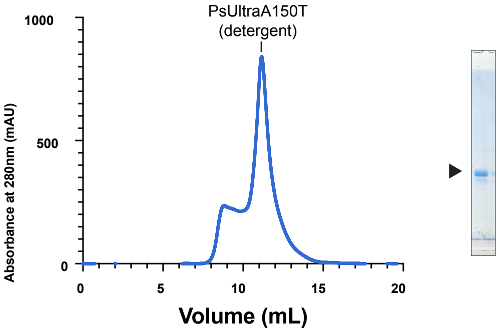


PsUltraA150T
(detergent)
Absorbance at 280nm (mAU)
1000
500
0
0
5
10
15
20
Volume (mL)


**B**

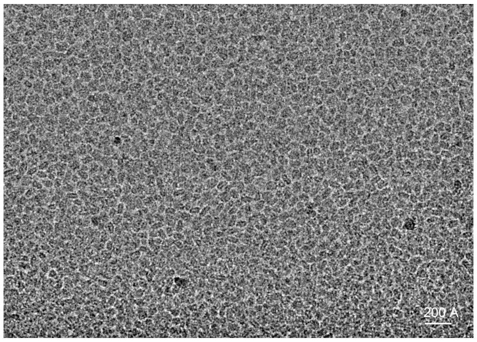


200 Å


**C**

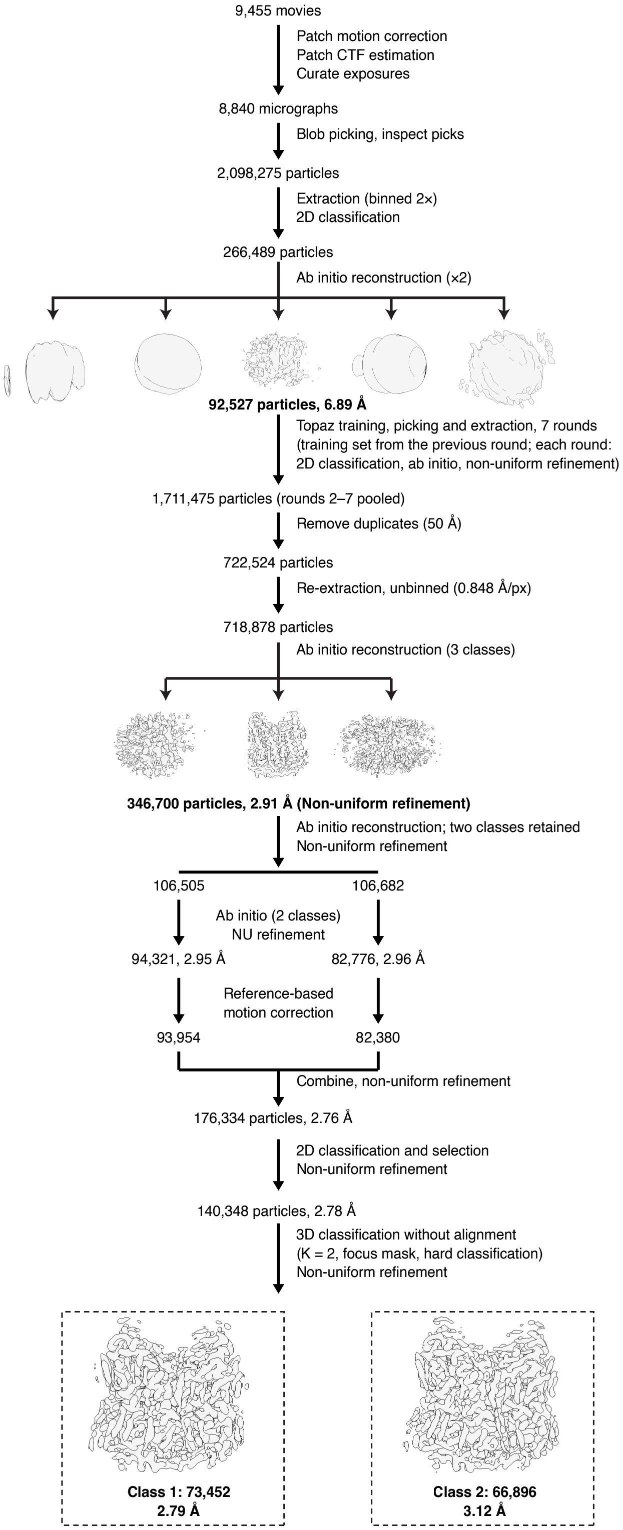


9,455 movies
Patch motion correction
Patch CTF estimation
Curate exposures
8,840 micrographs
Blob picking, inspect picks
2,098,275 particles
Extraction (binned 2×)
2D classification
266,489 particles
Ab initio reconstruction (×2)
92,527 particles, 6.89 Å
Topaz training, picking and extraction, 7 rounds
(training set from the previous round; each round:
2D classification, ab initio, non-uniform refinement)
1,711,475 particles (rounds 2–7 pooled)
Remove duplicates (50 Å)
722,524 particles
Re-extraction, unbinned (0.848 Å/px)
718,878 particles
Ab initio reconstruction (3 classes)
346,700 particles, 2.91 Å (Non-uniform refinement)
Ab initio reconstruction; two classes retained
Non-uniform refinement
106,505
106,682
Ab initio (2 classes)
NU refinement
94,321, 2.95 Å
82,776, 2.96 Å
Reference-based
motion correction
93,954
82,380
Combine, non-uniform refinement
176,334 particles, 2.76 Å
2D classification and selection
Non-uniform refinement
140,348 particles, 2.78 Å
3D classification without alignment
(K = 2, focus mask, hard classification)
Non-uniform refinement
Class 1: 73,452
2.79 Å
Class 2: 66,896
3.12 Å


**D**

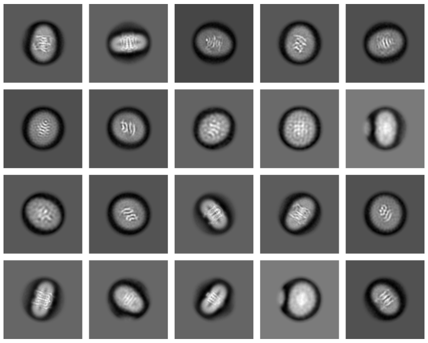

**E**

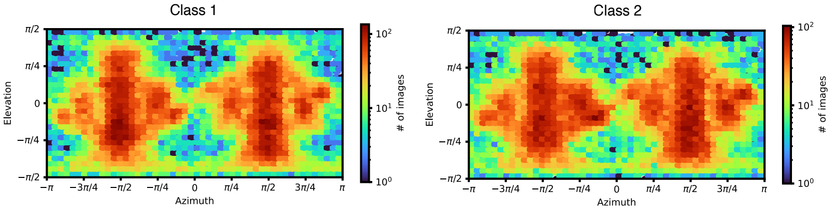


Class 1
Elevation
$\pi/2$
$\pi/4$
0
$-\pi/4$
$-\pi/2$
$-\pi$
$-3\pi/4$
$-\pi/2$
$-\pi/4$
0
$\pi/4$
$\pi/2$
$3\pi/4$
$\pi$
Azimuth
# of images
$10^2$
$10^1$
$10^0$
Class 2
Elevation
$\pi/2$
$\pi/4$
0
$-\pi/4$
$-\pi/2$
$-\pi$
$-3\pi/4$
$-\pi/2$
$-\pi/4$
0
$\pi/4$
$\pi/2$
$3\pi/4$
$\pi$
Azimuth
# of images
$10^2$
$10^1$
$10^0$


**F**

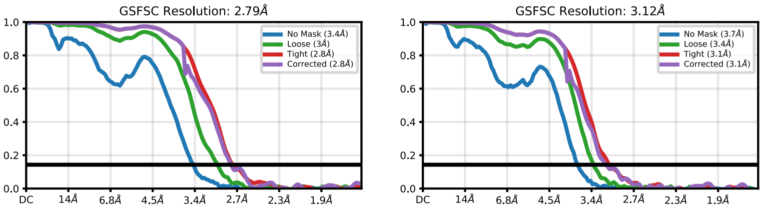


GSFSC Resolution: 2.79Å
No Mask (3.4Å)
Loose (3Å)
Tight (2.8Å)
Corrected (2.8Å)
1.0
0.8
0.6
0.4
0.2
0.0
DC
14Å
6.8Å
4.5Å
3.4Å
2.7Å
2.3Å
1.9Å
GSFSC Resolution: 3.12Å
No Mask (3.7Å)
Loose (3.4Å)
Tight (3.1Å)
Corrected (3.1Å)
1.0
0.8
0.6
0.4
0.2
0.0
DC
14Å
6.8Å
4.5Å
3.4Å
2.7Å
2.3Å
1.9Å


**G**

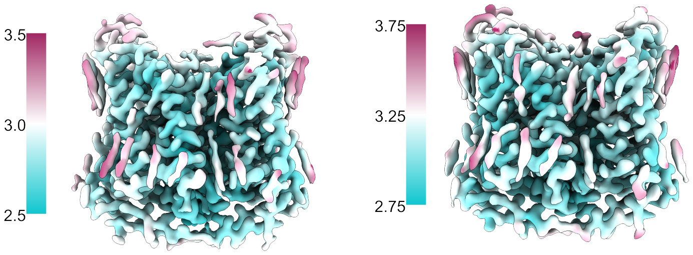


3.5
3.0
2.5
3.75
3.25
2.75

**Supplementary Figure S7. Cryo-EM processing of light-exposed PsUltra-A150T in GDN.**
**(A)** Size-exclusion chromatography of PsUltra-A150T. **(B)** Representative motion-corrected micrograph; scale bar, 200 Å. **(C)** Processing workflow, from 9,455 collected micrographs to the final 73,452- and 66,896-particle reconstructions, with the resolutions reached at each non-uniform refinement. **(D)** Representative 2D class averages from the particle stack used for the final reconstruction. **(E)** Angular distribution of the particles contributing to the final map. **(F)** Gold-standard FSC curves (no mask, loose, tight and corrected); the corrected curve crosses FSC = 0.143 at 2.79 and 3.12 Å. **(G)** The final maps colored by local resolution (color scale 2.5–3.5 Å for Class 1, 2.75–3.75 Å for Class 2).

### Supplementary Table S1. Cryo-EM data collection, refinement and validation statistics.

| | PsChR2 dark state | PsUltra-A150T dark state | PsUltra-A150T light-exposed class 1 | PsUltra-A150T light-exposed class 2 |
| --- | --- | --- | --- | --- |
| **Data collection and processing** | | | | |
| Microscope | Titan Krios G2 | Titan Krios G3i | Titan Krios G3i | Titan Krios G3i |
| Voltage (kV) | 300 | 300 | 300 | 300 |
| Detector | Gatan K3 | Gatan K3 | Gatan K3 | Gatan K3 |
| Pixel size (Å) | 0.7311 | 0.848 | 0.848 | 0.848 |
| Total exposure (e-/Å2) | 50.0 | 50 | 50 | 50 |
| Defocus range (um) | -0.6 to -1.8 | -0.5 to -1.6 | -0.6 to -1.6 | -0.6 to -1.6 |
| Micrographs collected | 7,007 | 7,696 | 9,455 | 9,455 |
| Initial particles | 2,190,885 | 1,123,722 | 2,098,275 | 2,098,275 |
| Final particles | 171,520 | 89,721 | 73,452 | 66,896 |
| Symmetry imposed | C1 | C1 | C1 | C1 |
| Map resolution, FSC 0.143 (Å) | 2.81 | 2.81 | 2.79 | 3.12 |
| Map resolution range (Å) | 2.65–3.01 | 2.65–3.22 | 2.59–3.10 | 2.87–3.35 |
| Map sharpening B-factor (A2) | −114.2 | −97.4 | −82.1 | −103.7 |
| **Refinement** | | | | |
| Initial model used | De novo | PsChR2 dark | PsUltra-A150T dark | PsUltra-A150T dark |
| Model resolution, FSC(map,model)=0.5 (Å) | 2.99 | 2.93 | 2.86 | 3.28 |
| Model resolution, FSC(map,model)=0.143(Å) | 2.76 | 2.76 | 2.74 | 3.05 |
| d99 (Å) | 3.06 | 3.07 | 3.04 | 3.43 |
| d_model (Å) | 3.20 | 3.10 | 3.00 | 3.50 |
| **Model composition** | | | | |
| Non-hydrogen atoms | 4691 | 4999 | 5002 | 5048 |
| Protein residues | 520 | 562 | 562 | 562 |
| Retinal (LYR) | 2 | 2 | 2 | 2 (two conformers each) |
| Lipid (PEE) | 36 | 35 | 35 | 35 |
| Water | 27 | 29 | 31 | 21 |
| Estimated B-factors ($Å^2$) | | | | |
| Overall mean | 59.6 | 66.1 | 63.3 | 95.8 |
| Protein mean | 58.4 | 65.6 | 62.9 | 96.1 |
| Ligand mean | 70.2 | 71.5 | 69.1 | 94.0 |
| Water mean | 49.2 | 55.0 | 47.3 | 80.3 |
| Overall min / max | 20.3 / 127.4 | 29.6 / 173.2 | 16.7 / 179.9 | 48.3 / 213.4 |
| **Map-model fit** | | | | |
| CC_mask | 0.8461 | 0.8684 | 0.8746 | 0.8123 |
| CC_volume | 0.8197 | 0.8419 | 0.8449 | 0.7964 |
| CC_peaks | 0.6117 | 0.6238 | 0.6430 | 0.5271 |
| CC_box | 0.6178 | 0.6399 | 0.6502 | 0.5572 |
| **Validation** | | | | |
| MolProbity score | 0.87 | 0.70 | 0.85 | 0.96 |
| Clashscore | 1.38 | 0.60 | 1.29 | 1.47 |
| Rotamer outliers (%) | 0.2 | 0.2 | 0.6 | 0.8 |
| Ramachandran favored (%) | 98.2 | 98.4 | 98.4 | 97.6 |
| Ramachandran outliers (%) | 0.00 | 0.00 | 0.00 | 0.00 |
| Rama-Z | 1.84 ± 0.36 | 2.19 ± 0.36 | 1.87 ± 0.36 | 1.64 ± 0.35 |
| Cβ deviations | 0 / 478 | 0 / 520 | 0 / 520 | 0 / 522 |
| CaBLAM outliers (%) | 1.0 | 0.9 | 0.9 | 1.1 |
| Cis prolines | 2 / 20 | 2 / 22 | 2 / 22 | 2 / 22 |
| Bad bonds / bad angles | 0 / 0 | 0 / 0 | 0 / 0 | 0 / 0 |

### Supplementary Table S2. Photocurrent properties of PsChR2 variants and reference channelrhodopsins.

| ***Construct*** | ***Peak current (pA)*** | ***$ED_{50}$ (mW/mm$^2$)*** | ***$\tau_{off}$, 5 ms flash (ms)*** | ***$\tau_{off}$, 300 ms step (ms)*** | ***$\tau_{on}$ (ms)*** | ***$\tau_{inact}$ (ms)*** | ***Steady state / peak*** |
| --- | --- | --- | --- | --- | --- | --- | --- |
| ***Wild type*** | | | | | | | |
| ***PsChR2*** | 790 ± 105 (16) | 0.17 ± 0.02 (16) | 7.2 ± 0.5 (16) | 8.0 ± 0.4 (16) | 0.78 ± 0.05 (16) | 24.0 ± 0.6 (16) | 0.39 ± 0.02 (16) |
| ***Single substitutions*** | | | | | | | |
| ***T38L*** | 715 ± 168 (7) | 0.62 ± 0.05 (7) | 5.5 ± 0.4 (7) | 8.0 ± 0.6 (7) | 1.35 ± 0.07 (7) | 32.2 ± 1.7 (7) | 0.33 ± 0.02 (7) |
| ***Y52F*** | 8 ± 3 (3) | – | – | – | – | – | – |
| ***E73D*** | 99 ± 4 (3) | 0.316 ± 0.003 (3) | 5.7 ± 0.4 (2) | 24.2 ± 9.8 (3) | 1.29 ± 0.01 (2) | – | 0.83 ± 0.04 (3) |
| ***E73Q*** | 538 ± 301 (4) | 0.52 ± 0.01 (3) | 10.1 ± 0.4 (3) | 14.3 ± 3.2 (3) | 1.60 ± 0.15 (3) | 30.5 ± 2.6 (3) | 0.29 ± 0.03 (4) |
| ***I77A*** | 2090 ± 247 (11) | 0.27 ± 0.04 (11) | 13.9 ± 1.6 (9) | 23.0 ± 2.4 (9) | 0.68 ± 0.08 (11) | 15.9 ± 1.2 (11) | 0.57 ± 0.01 (11) |
| ***Y82F*** | 46 ± 8 (3) | 0.43 ± 0.09 (3) | 15.3 ± 4.8 (3) | 12.4 ± 2.7 (3) | 2.29 ± 0.19 (3) | 43.6 ± 6.7 (3) | 0.42 ± 0.03 (3) |
| ***F85V*** | 273 ± 240 (2) | 0.56 (1) | 5.4 (1) | 5.7 (1) | 1.09 (1) | 21.0 (1) | 0.48 (1) |
| ***M90T*** | 174 ± 68 (3) | 0.42 ± 0.04 (3) | 10.9 ± 3.7 (3) | 16.4 ± 10.7 (2) | 1.06 ± 0.16 (3) | 21.1 ± 4.1 (2) | 0.54 ± 0.09 (2) |
| ***E106D*** | 666 ± 37 (5) | 0.17 ± 0.02 (5) | 3.5 ± 0.1 (5) | 26.7 ± 8.3 (5) | 0.67 ± 0.02 (5) | 7.7 ± 0.2 (5) | 0.18 ± 0.01 (5) |
| ***T110A*** | 6 ± 1 (3) | – | – | – | – | – | – |
| ***I114Q*** | 11 ± 1 (3) | – | – | – | – | – | – |
| ***L115C*** | 1385 ± 228 (5) | 0.10 ± 0.01 (5) | 9.1 ± 0.7 (5) | 19.0 ± 2.3 (5) | 0.57 ± 0.03 (5) | 22.8 ± 5.5 (5) | 0.88 ± 0.01 (5) |
| ***D139C*** | 53 ± 15 (4) | 0.18 ± 0.02 (3) | 1343 ± 202 (3) | 1552 ± 279 (4) | 4.11 ± 0.19 (3) | n.i. | 0.93 ± 0.02 (4) |
| ***D139H*** | 777 ± 118 (4) | 0.36 ± 0.04 (4) | 162 ± 21 (3) | ≥638 ± 81 (3) | 1.72 ± 0.12 (4) | n.i. | 0.992 ± 0.001 (4) |
| ***G142A*** | 1022 ± 130 (8) | 0.23 ± 0.03 (8) | 25.7 ± 5.1 (8) | 45.1 ± 8.8 (8) | 0.85 ± 0.09 (8) | 31.4 ± 2.9 (8) | 0.49 ± 0.03 (8) |
| ***A150T*** | 1166 ± 297 (4) | 0.16 ± 0.03 (4) | 12.9 ± 0.5 (4) | 14.4 ± 0.5 (4) | 0.93 ± 0.08 (4) | 25.7 ± 0.8 (4) | 0.64 ± 0.01 (4) |
| ***F172Y*** | 14 ± 3 (3) | – | 76.7 (1) | 69.7 (1) | – | – | – |
| ***E181R*** | 17 ± 6 (3) | – | – | – | – | – | – |
| ***Y184H*** | 282 ± 139 (3) | 0.52 ± 0.01 (2) | 7.5 ± 0.1 (2) | 9.0 ± 1.3 (2) | 1.40 ± 0.07 (2) | 33.4 ± 0.3 (2) | 0.34 ± 0.03 (2) |
| ***F202S*** | 243 ± 98 (3) | 0.21 ± 0.04 (3) | 8.6 ± 1.0 (3) | 14.4 ± 2.3 (3) | 1.21 ± 0.18 (3) | 19.1 ± 1.6 (2) | 0.83 ± 0.01 (3) |
| ***F209Y*** | 1398 ± 108 (5) | 0.12 ± 0.01 (5) | 10.4 ± 0.5 (5) | 29.2 ± 5.5 (5) | 0.70 ± 0.01 (5) | 34.8 ± 0.4 (5) | 0.48 ± 0.02 (5) |
| ***W225A*** | 1928 ± 670 (3) | 0.19 ± 0.02 (3) | 6.9 ± 0.6 (3) | 13.5 ± 0.7 (3) | 0.79 ± 0.07 (3) | 20.9 ± 0.6 (3) | 0.35 ± 0.03 (3) |
| ***W225P*** | 280 ± 241 (2) | 0.47 (1) | 6.7 (1) | 8.2 (1) | 0.87 (1) | 18.6 (1) | 0.42 ± 0.06 (2) |
| ***A226Y*** | 9 ± 2 (3) | – | – | – | – | – | – |
| ***D236E*** | 12 ± 4 (3) | – | – | – | – | – | – |
| ***D236N*** | 25 ± 9 (3) | – | – | – | – | – | – |
| ***S239A*** | 581 ± 157 (3) | 0.16 ± 0.01 (3) | 11.8 ± 1.4 (3) | 12.0 ± 0.9 (3) | 0.54 ± 0.04 (3) | 23.3 ± 1.1 (3) | 0.51 ± 0.04 (3) |
| ***K256E*** | 59 ± 29 (3) | 0.62 ± 0.07 (3) | 6.9 ± 0.7 (3) | 5.7 (1) | 1.63 (1) | 24.6 ± 0.3 (2) | 0.27 (1) |
| ***Combinations*** | | | | | | | |
| ***PsUltra*** | 4278 ± 494 (9) | 0.11 ± 0.02 (9) | 24.6 ± 3.2 (9) | 43.6 ± 4.5 (9) | 0.36 ± 0.02 (9) | 12.0 ± 0.8 (9) | 0.61 ± 0.02 (9) |
| ***PsUltra-F209Y*** | 3607 ± 591 (5) | 0.19 ± 0.01 (5) | 70.7 ± 5.4 (5) | 98.7 ± 3.3 (5) | 1.35 ± 0.13 (5) | 29.3 ± 2.9 (5) | 0.89 ± 0.02 (5) |
| ***PsUltra-A150T*** | 2406 ± 368 (7) | 0.13 ± 0.01 (7) | 118 ± 12 (7) | 174 ± 51 (7) | 0.67 ± 0.05 (7) | 18.6 ± 0.8 (7) | 0.77 ± 0.01 (7) |
| ***Reference channelrhodopsins*** | | | | | | | |
| ***CheRiff*** | 1024 ± 58 (5) | 0.30 ± 0.01 (5) | 5.5 ± 0.2 (5) | 5.5 ± 0.2 (5) | 0.92 ± 0.03 (5) | 56.2 ± 4.2 (5) | 0.61 ± 0.01 (5) |
| ***CoChR*** | 1011 ± 282 (5) | 0.18 ± 0.02 (5) | 12.8 ± 1.7 (5) | 12.2 ± 1.3 (5) | 1.43 ± 0.09 (5) | 18.4 ± 1.6 (5) | 0.45 ± 0.02 (5) |

Values are mean ± s.e.m. (n = cells). All measurements used 440 nm light in whole-cell voltage clamp. Constructs fitted with two exponentials are reported as the amplitude-weighted time constant; individual components are given in Supplementary Table S3. n.i., no inactivation (current did not decline during the step). –, not determined (no detectable photocurrent, or no fit with $r^2 \geq 0.5$).

### Supplementary Table S3. Components of two-exponential fits.

| ***Construct*** | $\tau_1$ ***(ms)*** | $\tau_1$ ***amplitude (%)*** | $\tau_2$ ***(ms)*** | $\tau_2$ ***amplitude (%)*** | ***Weighted*** $\tau$ ***(ms)*** |
| --- | --- | --- | --- | --- | --- |
| ***Closing after a 5 ms flash*** | | | | | |
| ***I77A*** | 7.6 ± 0.5 (9) | 84 ± 2 (9) | 47.3 ± 7.5 (9) | 16 ± 2 (9) | 13.9 ± 1.6 (9) |
| ***G142A*** | 9.5 ± 0.9 (8) | 81 ± 5 (8) | 95.1 ± 10.4 (8) | 19 ± 5 (8) | 25.7 ± 5.1 (8) |
| ***D139H*** | 8.3 ± 0.7 (3) | 59 ± 2 (3) | 381 ± 37 (3) | 41 ± 2 (3) | 162 ± 21 (3) |
| ***PsUltra*** | 6.6 ± 1.6 (9) | 60 ± 3 (9) | 53.3 ± 7.8 (9) | 40 ± 3 (9) | 24.6 ± 3.2 (9) |
| ***PsUltra-F209Y*** | 21.3 ± 3.4 (5) | 57 ± 2 (5) | 137 ± 9 (5) | 43 ± 2 (5) | 70.7 ± 5.4 (5) |
| ***PsUltra-A150T*** | 47.0 ± 3.2 (7) | 82 ± 2 (7) | 442 ± 20 (7) | 18 ± 2 (7) | 118 ± 12 (7) |
| ***Closing after a 300 ms step*** | | | | | |
| ***I77A*** | 11.2 ± 2.2 (9) | 65 ± 8 (9) | 66.0 ± 18.3 (9) | 35 ± 8 (9) | 23.0 ± 2.4 (9) |
| ***G142A*** | 12.7 ± 3.9 (8) | 65 ± 4 (8) | 104 ± 13 (8) | 35 ± 4 (8) | 45.1 ± 8.8 (8) |
| ***F209Y*** | 7.9 ± 0.2 (5) | 81 ± 4 (5) | 116 ± 6 (5) | 19 ± 4 (5) | 29.2 ± 5.5 (5) |
| ***L115C*** | 7.5 ± 0.6 (5) | 91.9 ± 0.4 (5) | 147 ± 16 (5) | 8.1 ± 0.4 (5) | 19.0 ± 2.3 (5) |
| ***W225A*** | 4.6 ± 0.4 (3) | 75 ± 2 (3) | 40.1 ± 4.1 (3) | 25 ± 2 (3) | 13.5 ± 0.7 (3) |
| ***PsUltra*** | 23.0 ± 5.2 (9) | 68 ± 10 (9) | 149 ± 36 (9) | 32 ± 10 (9) | 43.6 ± 4.5 (9) |
| ***PsUltra-F209Y*** | 43.6 ± 3.7 (5) | 58 ± 4 (5) | 177 ± 13 (5) | 42 ± 4 (5) | 98.7 ± 3.3 (5) |
| ***PsUltra-A150T*** | 50.6 ± 3.3 (7) | 82 ± 2 (7) | 950 ± 525 (7) | 18 ± 2 (7) | 174 ± 51 (7) |
| ***Inactivation during a 300 ms step*** | | | | | |
| ***CheRiff*** | 6.0 ± 0.3 (5) | 52 ± 2 (5) | 109 ± 6 (5) | 48 ± 2 (5) | 56.2 ± 4.2 (5) |

Values are mean ± s.e.m. (n = cells). τ1 and τ2 are the fast and slow time constants of two-exponential fits, with amplitudes as a percentage of the total. Weighted τ = (A1τ1 + A2τ2)/(A1 + A2), as reported in Supplementary Table S2.

### Supplementary Table S4. Fold change relative to PsChR2 for each photocurrent parameter.

| ***Construct*** | ***Peak current*** | $ED_{50}$ | $\tau_{off}$***, 5 ms flash*** | $\tau_{off}$***, 300 ms step*** | $\tau_{on}$ | $\tau_{inact}$ | ***Steady state / peak (Δ)*** |
| --- | --- | --- | --- | --- | --- | --- | --- |
| ***PsChR2 (reference)*** | 665 pA | 0.16 $mW/mm^2$ | 7.0 ms | 7.8 ms | 0.76 ms | 23.9 ms | 0.39 |
| ***Single substitutions*** | | | | | | | |
| ***T38L*** | 0.88 | $3.91^{****}$ | 0.78 | 1.01 | $1.77^{****}$ | $1.34^{*}$ | −0.06 |
| ***Y52F*** | 0.01 | – | – | – | – | – | – |
| ***E73D*** | $0.15^{****}$ | $2.01^{*}$ | 0.82 | 2.67 | $1.70^{****}$ | – | $+0.44^{*}$ |
| ***E73Q*** | 0.30 | $3.31^{****}$ | $1.45^{**}$ | 1.76 | $2.09^{*}$ | 1.27 | −0.10 |
| ***I77A*** | $2.90^{***}$ | 1.50 | $1.89^{**}$ | $2.83^{****}$ | 0.83 | $0.65^{**}$ | $+0.18^{****}$ |
| ***Y82F*** | $0.07^{****}$ | $2.64^{***}$ | 2.00 | 1.52 | $3.00^{**}$ | 1.78 | +0.03 |
| ***F85V*** | 0.20 | 3.58 | 0.77 | 0.73 | 1.44 | 0.88 | +0.09 |
| ***M90T*** | 0.23 | $2.65^{***}$ | 1.38 | 1.59 | 1.37 | 0.87 | +0.15 |
| ***E106D*** | 0.99 | 1.07 | $0.50^{****}$ | 2.89 | 0.88 | $0.32^{****}$ | $-0.21^{****}$ |
| ***T110A*** | 0.01 | – | – | – | – | – | – |
| ***I114Q*** | 0.02 | – | – | – | – | – | – |
| ***L115C*** | 1.96 | 0.64 | 1.29 | $2.37^{*}$ | 0.75 | 0.88 | $+0.49^{****}$ |
| ***D139C*** | $0.07^{*}$ | 1.16 | 188 | 191 | $5.41^{****}$ | n.i. | $+0.54^{****}$ |
| ***D139H*** | 1.12 | $2.22^{**}$ | $22.7^{**}$ | 80.6 | $2.26^{***}$ | n.i. | $+0.60^{****}$ |
| ***G142A*** | 1.45 | 1.38 | $3.32^{**}$ | $5.21^{***}$ | 1.07 | 1.27 | +0.10 |
| ***A150T*** | 1.55 | 0.99 | $1.84^{****}$ | $1.85^{****}$ | 1.22 | 1.08 | $+0.25^{****}$ |
| ***F172Y*** | 0.02 | – | 11.0 | 8.94 | – | – | – |
| ***E181R*** | 0.02 | – | – | – | – | – | – |
| ***Y184H*** | 0.17 | $3.29^{***}$ | 1.07 | 1.15 | $1.84^{**}$ | $1.40^{****}$ | −0.05 |
| ***F202S*** | 0.30 | 1.28 | 1.21 | 1.80 | 1.56 | 0.80 | $+0.44^{****}$ |
| ***F209Y*** | $2.08^{*}$ | 0.73 | $1.48^{**}$ | $3.54^{**}$ | 0.93 | $1.46^{****}$ | +0.09 |
| ***W225A*** | 2.49 | 1.19 | 0.99 | $1.72^{**}$ | 1.03 | 0.88 | −0.04 |
| ***W225P*** | 0.21 | 3.01 | 0.96 | 1.06 | 1.15 | 0.78 | +0.03 |
| ***A226Y*** | 0.01 | – | – | – | – | – | – |
| ***D236E*** | 0.02 | – | – | – | – | – | – |
| ***D236N*** | 0.03 | – | – | – | – | – | – |
| ***S239A*** | 0.82 | 1.03 | 1.66 | 1.53 | 0.71 | 0.97 | +0.12 |
| ***K256E*** | 0.07 | $3.85^{****}$ | 0.98 | 0.73 | 2.15 | 1.03 | −0.12 |
| ***Combinations*** | | | | | | | |
| ***PsUltra*** | $6.12^{****}$ | $0.64^{*}$ | $3.32^{****}$ | $5.36^{****}$ | $0.47^{****}$ | $0.50^{****}$ | $+0.22^{****}$ |
| ***PsUltra-F209Y*** | $5.15^{***}$ | 1.20 | $10.0^{****}$ | $12.6^{****}$ | $1.75^{*}$ | 1.21 | $+0.50^{****}$ |
| ***PsUltra-A150T*** | $3.36^{**}$ | 0.83 | $16.5^{****}$ | $18.9^{****}$ | 0.87 | $0.77^{*}$ | $+0.38^{****}$ |
| ***Reference channelrhodopsins*** | | | | | | | |
| ***CheRiff*** | 1.53 | $1.92^{**}$ | 0.79 | $0.70^{***}$ | 1.21 | $2.33^{**}$ | $+0.22^{****}$ |
| ***CoChR*** | 1.31 | 1.12 | 1.76 | 1.52 | $1.87^{***}$ | 0.76 | +0.06 |

Values are fold change relative to PsChR2 (wild type), calculated as the ratio of geometric means. Values below 1 indicate a smaller current, higher light sensitivity (lower ED50) or faster kinetics than PsChR2. Steady state / peak is given as the difference from PsChR2. Comparisons were made with Brown-Forsythe and Welch ANOVA followed by Dunnett's T3 multiple comparisons test, one-way ANOVA with Dunnett's multiple comparisons test (for $ED_{50}$), and Brown-Forsythe and Welch ANOVA with Dunnett's T3 test (for steady state/peak). $*P < 0.05$, $**P < 0.01$, $***P < 0.001$, $****P < 0.0001$. n.i., no inactivation; –, not determined. Underlying values are in Supplementary Table S2.
